# Methionine acquisition via the MetQNP transporter promotes innate immune evasion and virulence in *Streptococcus pyogenes*

**DOI:** 10.64898/2026.12.11.773442

**Authors:** Aolani A. Perry, Sarah E. Davis, Kevin S. McIver

**Affiliations:** Department of Cell Biology and Molecular Genetics, Maryland Pathogen Research Institute, University of Maryland, College Park, MD 20742

## Abstract

*Streptococcus pyogenes* (Group A Streptococcus, GAS) is a Gram-positive, human specific pathogen that causes non-invasive as well as life-threatening invasive diseases. As a pathogen that is auxotrophic for at least 15 amino acids, GAS facilitates pathogenesis through the sequestration of amino acids and other nutrients from the host biological fluids and tissues. Tn-seq screens with M1T1 GAS 5448 have identified the *metQNP* operon as important for GAS fitness in murine soft tissue, and for pharyngitis and necrotizing myositis in non-human primates, suggesting methionine transport is essential in the host. MetQNP is predicted to be a D-methionine ABC transporter composed of the MetQ substrate binding protein, the MetN ATPase, and the MetP permease. Yet, the role of the *metQNP* locus in uptake, virulence and immune modulation has yet to be investigated in GAS. Here, we found that MetQ has binding affinities for both enantiomers of methionine (L- and D-) and methionine sulfoxide. We found that the transcriptional regulator, CpsY, is required for activation of *metQNP* transcription in low methionine environments. A non-polar mutant of *metNP (ΔmetNP)* exhibited growth defects in nutrient limiting medium, and increased susceptibility to killing by human neutrophils, reactive species, and *ex vivo* growth in whole human blood. The *ΔmetNP* mutant was attenuated during murine soft tissue infection and exhibited decreased SLS activity compared to WT. Our results reveal that the MetQNP transporter and methionine play an important role in GAS pathophysiology and innate immune evasion during infection.

## INTRODUCTION

*Streptococcus pyogenes* (the Group A *Streptococcus*, GAS) is a Gram-positive bacterium that causes significant clinical morbidity, resulting in over 1 million new cases and ∼500,000 deaths annually (1, 2) As a human-specific pathogen, GAS can cause localized infection (*e.g.,* pharyngitis, cellulitis) and disseminate into sterile tissues leading to systemic disease (*e.g.,* necrotizing fasciitis, toxic shock) (3). Since each tissue site possesses different nutritional profiles, GAS has adapted to maintain metabolic fitness in the human host (4). This has led to GAS losing many biosynthetic genes and streamlining its genome to rely heavily on obtaining nutrients directly from the human host environment, leading to a high degree of auxotrophy. In bacteria, the predominant family of importers belong to the ATP Binding Cassette (ABC) transporter superfamily (5).

ABC transporters couple ATP hydrolysis to the uptake and efflux of substances across the membrane in archaea, eukaryotes, and prokaryotes (5). They generally consist of two transmembrane domains and two nucleotide-binding domains that interact with ATP (6). ABC transporters involved in uptake are characterized as type I, type II, or type III importers and consist of an additional substrate binding protein (SBP) (7), (5). Type I importers facilitate medium affinity uptake of small nutrient substrates that include amino acids, sugars, ions, oligosaccharides, and short peptides. Type II importers generally facilitate high affinity uptake of larger molecules like cobalamin and siderophores. Type III importers include energy coupling factor transporters and import metal ions and vitamins (5, 7, 8). In Gram-positive bacteria, the SBPs are tethered to the transporter and are surface exposed (6). While SBPs can exhibit substrate binding promiscuity, they are often dedicated to their associated permease. However, permeases can be partnered with multiple SBPs (9, 10).

Notably, GAS is a multiple amino acid auxotroph for at least 15 canonical amino acids (4). During GAS proliferation, localized amino acid sources in physiological fluids can be depleted, leading to nutritional deficiencies. These deficient environments activate the bacterial stringent response, which upregulates the oligopeptide (Opp) and dipeptide (Dpp) ABC transporters (11, 12). These peptide transporters have been directly tied to the production of the secreted cysteine protease SpeB in GAS (11, 12). Virulence regulators (CovR, FasABC) and stand-alone regulators (CodY, Rgg) also regulate the expression of Opp and Dpp, highlighting a strong link between amino acid metabolism and virulence (4). Still, very few predicted ABC transporters have been linked to a specific amino acid substrate in GAS.

In multiple high-throughput transposon library screens used to identify GAS genes important for fitness in host environments, the *metQNP* locus (also annotated *atmBDE*) encoding a putative ABC importer has been implicated for fitness in human whole blood (13), in the soft tissue of mice (14), and for pharyngeal colonization and necrotizing myositis in non-human primates (NHP) (15, 16). This suggested that *metQNP* is important for nutrient acquisition during both localized and systemic GAS infections. A comprehensive RNA-seq analysis of transcriptional start sites in GAS found that *metQNP* was expressed as an operon (17). The *metQNP* locus is annotated as a putative Type 1 D-methionine ABC transporter, consisting of the SBP (MetQ), the ATPase (MetN), and the membrane permease (MetP). GAS is auxotrophic for methionine, which is an essential amino acid that is important for protein initiation as well as the S-adenosylmethionine (SAM) pathway. The SAM pathway is vital for methylation, gene regulation, cellular repair, nucleic acid synthesis, lipid synthesis and quorum sensing (18, 19).

Previous work in *Streptococcus* regarding MetQNP (AtmBDE) has mainly focused on its regulation and the MetQ SBP. In *S. pneumoniae,* a methionine prototroph, MetQ was found to bind L-methionine with high affinity, and D-methionine and DL-homocysteine with lower affinity. This work also found that Δ*metQ*-infected mice exhibited similar bacterial loads as WT-infected mice and could cause significant infection (20). In contrast, work in *S. suis*, a methionine auxotroph, showed significant growth defects of *ΔmetQ* in low methionine (5 mg/L) chemically defined medium (CDM), reduced intracellular survival in murine macrophages and reduced dissemination during murine infection (21). The LysR-type regulator MtaR (also annotated as CpsY and MetR) was found to regulate methionine transport in *S. agalactiae* (22, 23), *S. iniae* (24), and regulate the methionine biosynthetic pathway alongside MetQNP uptake in *S. mutans* (25). However, our lab found that the MtaR homolog, CpsY, in GAS did not regulate methionine uptake under the conditions tested (26). The only published data on MetQNP function in GAS came from the NHP necrotizing myositis Tn-seq screen, in which the authors further showed that a triple Δ*metQNP* mutant could not grow in a DMEM-based CDM without methionine supplementation (15). However, validation of methionine as the MetQNP substrate and its role in virulence and immune evasion have yet to be investigated in GAS.

In this study, we validate that MetQNP is a high affinity methionine transporter that imports both enantiomers of methionine and methionine sulfoxide. We demonstrate that the LysR-type regulator, CpsY senses and induces expression of the *metQNP* operon in the presence of low L-methionine concentrations. We also define a critical role for MetQNP in GAS systemic infection. Our findings demonstrate that the MetN ATPase and MetP permease are essential for survival in whole blood and resistance against neutrophil opsonophagocytic killing. We demonstrate that MetNP is needed for resistance against reactive non-radical stress as well as SLS hemolytic activity and dissemination during soft tissue infection. These findings expand our understanding of bacterial ABC transporters and their broader impacts in amino acid metabolism, virulence, and immune evasion.

## RESULTS

### The MetQNP importer supports growth in methionine-limiting environments

To validate if the *metQNP* operon is involved in methionine import in GAS, a non-polar double mutant (Δ*metNP)* and genetic rescue (*metNP*-R) were generated in the globally disseminated M1T1 strain 5448 (27) via allelic exchange. Growth was first characterized in nutrient-rich Todd Hewitt with yeast extract broth (THY) and in low glucose, high peptide C medium to mimic the nutritional profile of the subcutaneous fascia. No attenuated growth phenotypes for the WT, *ΔmetNP* mutant or *metNP*-R rescue strains were observed in either complex medium (**Fig. S1ACD**). Growth was then characterized in a methionine-sufficient (100 mg/L) Chemically Defined Medium (CDM-1) and growth of Δ*metNP* again mirrored WT and *metNP*-R growth (**Fig. S1BD**).

We next examined growth in a nutrient-limiting environment using modified RPMI 1640 medium without phenol red, supplemented with additional glucose, vitamins, and nucleobases to better support the growth of GAS (mRPMI). This mRPMI medium is used to mimic the nutritional profile of blood, featuring slightly elevated concentrations of L-methionine (15 mg/L) compared to physiological levels (∼2-7 mg/L) (28). In this environment, Δ*metNP* exhibited a significant growth defect (**Fig. 1AC**) that could be rescued when Tryptone amino acids and peptides were supplemented back into the medium (**Fig. 1BC**). Additionally, when D-methionine or L-methionine was supplemented into the medium at the same concentration of CDM-1 (100 mg/L), rescued growth of Δ*metNP* was only observed with L-methionine supplementation after 24 h (**Fig. 1DEF**). Interestingly, WT and the *metNP*-R rescue strain utilized D-methionine as the sole methionine source despite its rarity in nature and an absence of an annotated isomerase in the GAS genome (29). These data suggest the MetQNP is involved in methionine import and that GAS has alternative import mechanisms for taking up methionine from the environment.

**Figure 1:**
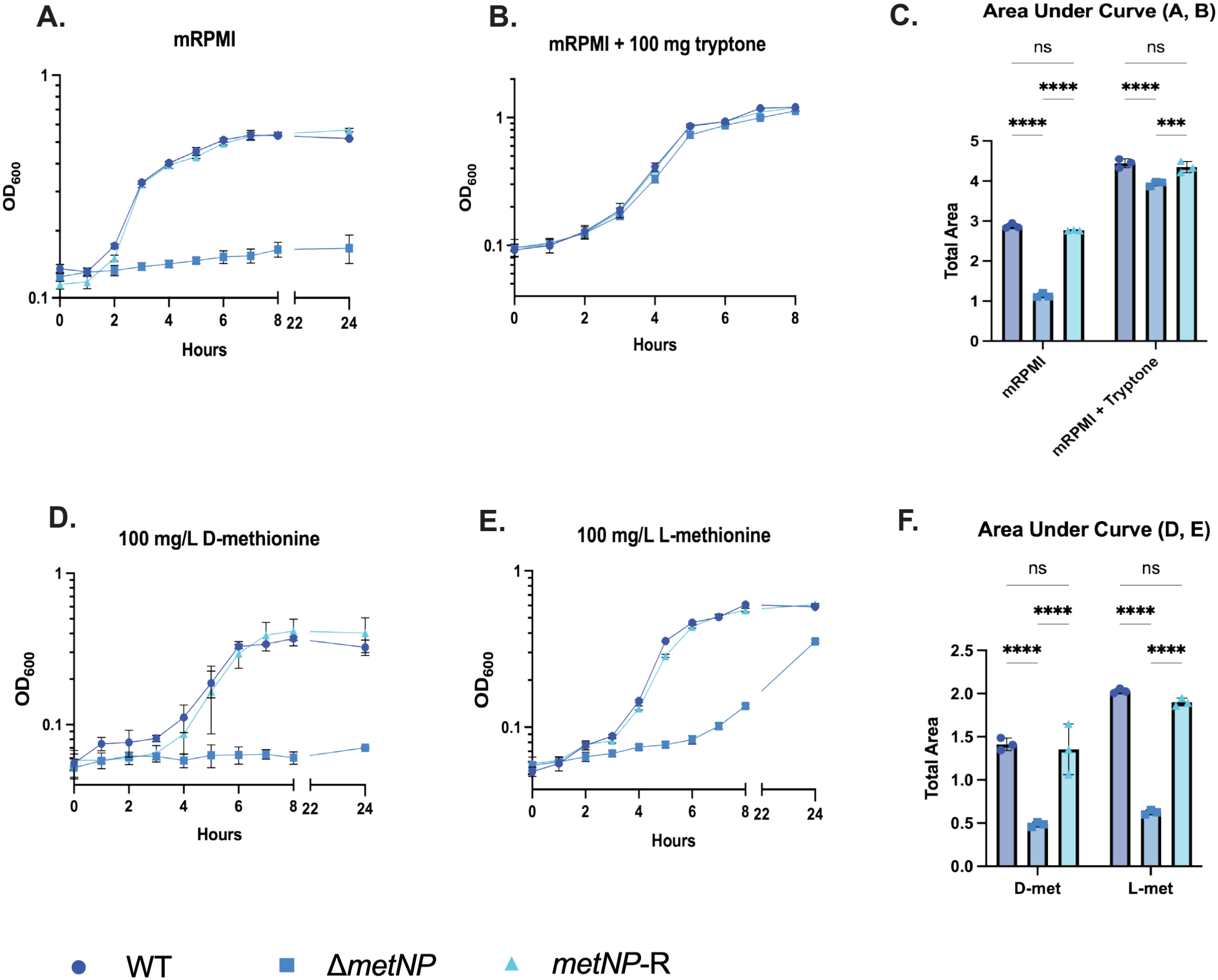
Supplementation of L-methionine and peptides rescues growth of Δ*metNP*. GAS strains were grown in **A)** mRPMI, **B)** mRPMI supplemented with Tryptone (100 mg), **D)** mRPMI supplemented with D-methionine (100 mg/L), and **E)** mRPMI supplemented with L-methionine (100 mg/L) as described in the methods. **C, F)** To measure differences in growth kinetics, the area under the curves was determined between 0 and 8 hours. A Two-way ANOVA and Tukey’s multiple comparisons test was performed to determine significance; *** p < 0.0002, **** p < 0.0001. Data represents an average of at least 3 biological replicates.

### Methionine-limiting conditions activate transcription of the *metQNP* operon in GAS

In view of GAS growth in methionine-limiting conditions and alternative methionine transporters, we next sought to determine the conditions needed to induce *metQNP* expression. A previous genomic comparison of methionine metabolism identified a conserved motif, TATAGTTTNAAACTATA in streptococcal organisms (30) later demonstrated in *S. mutans* to be a 17 bp palindromic sequence called the Met box that was required for transcriptional activation by the MetR regulator (25). We identified a putative Met box in the promoter region upstream of the *metQ* gene in GAS 5448 (**Fig. 2AB**). Given that the GAS regulator CpsY shares ∼83% sequence identity with MtaR and MetR, we modeled CpsY tetramer with the putative Met box in AlphaFold 3, consistent with canonical LysR-type transcriptional regulators (LTTRs) that bind DNA as tetramers. The model yielded high-confidence interface and structure scores (ipTM = 0.86, pTM = 0.88; **Fig S2A**), supporting a direct regulatory interaction. However, we did not find *metQNP* differentially expressed in a GAS Δ*cpsY* strain grown in rich THY media (26). Given that neither Δ*cpsY* nor Δ*metNP* strains exhibit any growth defects in THY (26), **Fig. S1A**), we suspected the medium was too nutrient rich to induce expression of *metQNP*. To test this, we grew the WT and Δ*cpsY* strains to mid-log in THY, pelleted the cells, and then resuspended (shocked) the cells for 2 h in mRPMI without methionine or with either L-methionine (100 mg/L) or D-methionine (100 mg/L) added. Total RNA was collected and *metQ* transcripts were evaluated using RT-qPCR. In the presence of L- or D-methionine, baseline expression of *metQ* was approximately 2-fold for both WT and Δ*cpsY* (**Fig. 2CD**). However, in the absence of L-methionine, *metQ* expression was induced over 1,000-fold (log2 = 20) in WT (**Fig. 2C**) whereas no induction was observed in Δ*cpsY* (**Fig. 2D**). In the absence of D-methionine, *metQ* expression was slightly reduced below baseline levels in both WT and Δ*cpsY* (**Fig. 2CD**), suggesting that CpsY acts as a transcriptional activator of *metQNP* in the absence of L-methionine and that L-methionine acts as a co-repressor when there are sufficient levels. Because *metQ* transcripts drop below the baseline without D-methionine, it may act as a co-inhibitor against L-methionine. Importantly, these data indicate that transcription of the *metQNP* transcript is induced only under conditions of L-methionine limitation and that this regulation requires the MtaR-homolog CpsY.

**Figure 2:**
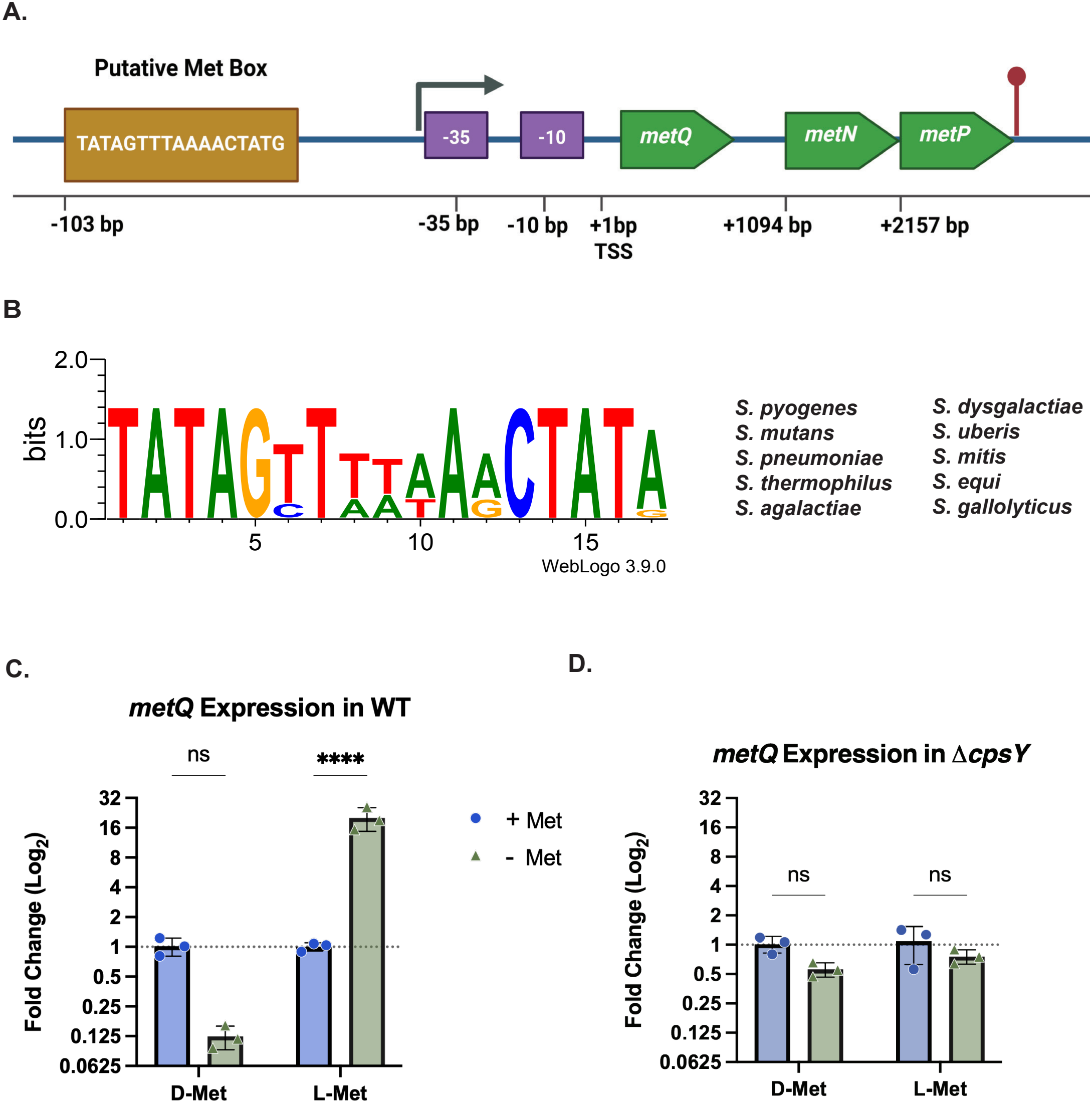
Induction of *metQ* transcript levels in the absence of L-methionine requires CpsY. **A)** Schematic of the *metQNP* operon (green) and promoter region. A putative Met box (yellow) is found upstream of the *metQNP* core promoter elements (purple). **B)** The sequence logo represents the Met Box sequences found upstream of the *metQ* gene in 10 different streptococcal species. Total stack height represents conservation (measured in bits). **C,D)** RT-qPCR analysis of *metQ* expression in **C)** WT and **D)** Δ*cpsY* GAS strains were grown in THY until mid-log, washed in saline, and resuspended in mRPMI for 2 h. mRPMI was supplemented with either 100 mg/L of L-methionine, D-methionine, or no methionine. A two-way ANOVA with Geisser-Greenhouse correction and an uncorrected Fischer’s LSD multiple comparisons test was performed to analyze differences in gene expression; **** p < 0.0001. Three biological replicates were used. Transcript levels were normalized to the control transcript *gyrA*. WT and Δ*cpsY* incubated with D- and L-methionine served as the calibrator references to calculate the ΔΔCt values for RT-qPCR.

### MetQ binds both enantiomers of methionine

To investigate MetQ binding to methionine, we performed a primary amino acid sequence alignment (MAFFT) with MetQ from *S. pneumoniae* (TIGR4)*, S. mutans* (UA159), and *S. agalactiae* (A909) and found that MetQ is highly conserved within streptococci (**Fig. S3A**). It was previously demonstrated that MetQ in *S. pneumoniae* has a strong affinity for L-methionine (K_d_ ∼25 nM) and weaker affinity for D-methionine (K_d_ ∼27µM) (20). Given that MetQ in GAS has ∼65% sequence identity to MetQ in *S. pneumoniae*, we hypothesized that we would also see stronger binding to L-methionine compared to D-methionine. To test this, we performed differential scanning fluorimetry (DSF) to measure MetQ thermal stability shifts in the presence of different amino acid substrates (31). In addition to L-methionine and D-methionine, candidate substrates tested included sulfur containing cysteine and non-polar, hydrophobic branch chain amino acids (isoleucine, leucine, valine) that exhibit methionine-like protein folding, as well as the charged amino acids histidine and arginine. Purified MetQ-His (1 µM) was incubated at increasing temperatures with 5X SYPRO Orange dye and 20 mM substrate, and an increase in melting temperatures (T_m_) derived from denaturation curves was used as an indicator of positive binding. Because the SYPRO Orange dye only control exhibited a background fluorescence peak between 60 and 80 °C (**Fig. S3B**), downstream T_m_ analyses were restricted to the 25-50°C unfolding transition (**Fig 3AB**). MetQ-His exhibited an increased thermal shift (+7°C) to L-methionine compared to D-methionine (+2°C), indicating greater protein stabilization and thus binding (**Fig. 3AB**). No other tested amino acid indicated potential binding to MetQ-His (**Fig. 3AB**).

**Figure 3:**
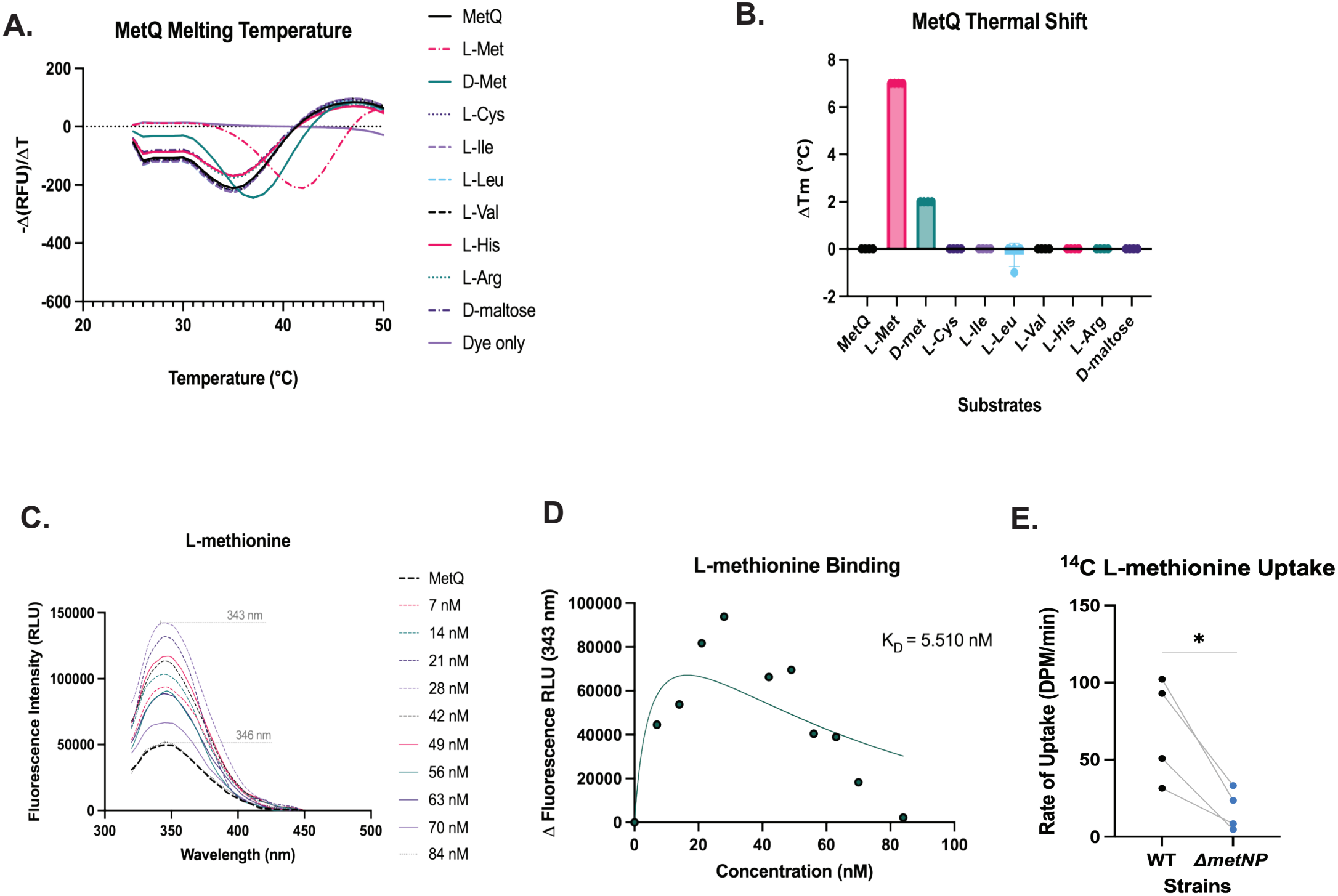
GAS utilizes MetQNP to bind and import L-methionine with high affinity. **A-B)** Differential scanning fluorimetry was used to screen amino acid binding candidates. 1 µM purified MetQ-His protein was combined with 20 mM of amino acid substrates. Protein unfolding and melting temperature was monitored by fluorescence. **A)** Melting temperatures (T_m_) were determined by the negative change in relative fluorescent units over time – (ΔRFU) / ΔT. **B)** The MetQ thermal shift was determined by calculating the change in T_m_ where ΔT_m_ = T_m_ protein + substrates – T_m_ protein alone. **C-D)** Intrinsic tryptophan fluorescence spectroscopy was performed to determine binding affinity. 50 nM of purified MetQ-His was combined with differing concentrations of L-methionine and incubated for 10 min at RT °C. MetQ tryptophan residues were excited at 280 nm and an emission spectrum between 320 and 450 nm were collected. **D)** Using fluorescent peaks at 343 nm, a non-linear hybrid-saturation decay curve was plotted to determine the equilibrium disassociation constant (K_D_). **E)** WT and Δ*metNP* strains were grown to mid-late log in THY, pelleted, and resuspended in saline with 50 µM of L-methionine and 1.5 µM ^14^C L-methionine. 150 µL aliquots were removed immediately (T_0_), after 5 min (T_5_), and vacuum filtered through Whatman paper membranes. Disintegrations per minute (DPM) were measured using a scintillation counter. Rate of uptake (DPM/min) was calculated by measuring the slope between T_0_ and T_5_. A paired t test was performed to determine differences between WT and Δ*metNP* strains; * p < 0.03.

Within our alignment, we also found conserved tryptophan residues in all 4 *streptococcal* strains, indicating that these resides may be important for MetQ binding (**Fig. S3A**). Based on this, we performed an intrinsic tryptophan fluorescence assay as an independent method to assess binding affinity. Briefly, purified MetQ-His (50 nM) was added to a titration of L- or D-methionine and each reaction was excited (280 nm) to target MetQ-His tryptophan residues and emission spectra were collected up to 450 nm. Due to optical artifacts in the 35 nM and 77 nM concentration replicates, these were excluded from downstream analysis for L-methionine binding **(Fig. 3CD)**. Titration with L-methionine and D-methionine induced emission peak (λ_max_) blue shifts of 3 nm and 1 nm respectively **(Fig. 3C, Fig. S3C)**., indicating that the tryptophan residues transitioned into a more hydrophobic environment upon substrate binding. Fluorescent intensity increased in a concentration-dependent manner, peaking at 28 nM (L-methionine) and 42 nM (D-methionine), before quenching at higher substrate concentrations **(Fig. S3CD, Fig. 3CD)**. To determine binding affinities while accounting for high concentration fluorescent signal quenching, the titration data were fit to a hybrid saturation-decay model using non-linear regression (see Methods). MetQ had an apparent K_D_ of 5.51 nM with L-methionine and a K_D_ of 10.71 nM with D-methionine, consistent with our DSF data showing higher stability with L-methionine compared to D-methionine **(Fig. S2CD, Fig. 3CD)**. Based on this, we concluded that MetQ binds both enantiomers of methionine, consistent with previous literature on MetQ binding in *Streptococcus*.

### MetQNP is the primary methionine importer

Given that MetQ binds both methionine enantiomers, and both WT and *metNP*-R strains could utilize D-methionine for growth, we hypothesized that MetQNP would be more efficient at L-methionine uptake. To focus on MetQNP and not alternative transporter activity, we measured the rate of uptake within minutes instead of hours. L-methionine uptake was selected as the focus because the L-enantiomer is the predominant form in host tissues. Briefly, strains were grown in THY to mid-late log, washed and resuspended with PBS, and normalized to an OD_600_ between 0.220-0.240. 50 µM of L-methionine and 1.5 µM ^14^ C-labeled L-methionine were added to the bacteria solution and aliquots were removed immediately (T_0_) and after 5 min (T_5_), recovered through vacuum filtration, and scintillation counts were measured to determine the rate of uptake. We found that the Δ*metNP* mutant had a 3.8-fold lower average uptake rate (17.4 DPM/min) compared to WT (69.3 DPM/min) (**Fig. 3E**), suggesting that the MetQNP accounts for ∼75% of L-methionine uptake during inducing conditions and is the primary transporter for methionine uptake.

### Methionine import is critical for survival in human blood and against neutrophil killing

To understand the impact of MetQNP on GAS pathogenicity, we first examined the survival rate of the Δ*metNP* mutant in whole human blood. Both *metQ* and *metN* were found to be important for fitness in whole human blood in an earlier high-throughput TraSH mutant screen of M1T1 GAS 5448 (13). Briefly, bacterial strains were grown to early-log in THY and exposed for 3 h to heparinized blood isolated from a donor who is naïve to M1T1 5448. To assess viability, CFU was calculated. As predicted, Δ*metNP* was completely killed compared to WT and the *metNP*-R rescue strain (**Fig. 4A**). Human blood consists mainly of serum (∼55%) and erythrocytes (∼45%). The serum contains most of the free methionine in the blood and contains complement components, such as C3b that are essential for opsonization. To combat complement, GAS utilizes potent virulence factors like M protein and C5a peptidase to degrade or inactivate opsonins (32). To determine whether Δ*metNP* could maintain viability with serum methionine levels and against early stages of the complement cascade, Δ*metNP* was grown in mRPMI with active or heat-inactive serum (**Fig. S4A**). CFUs over 8 h revealed that Δ*metNP* can grow in serum methionine concentrations. Interestingly, Δ*metNP* had higher CFUs at 8 h in active serum compared to heat inactive serum (**Fig. S4A**), suggesting that heat-labile serum components such as active proteases or complement-mediated membrane perturbations may facilitate the release and uptake of alternative methionine sources, partially compensating for the primary import defect.

**Figure 4:**
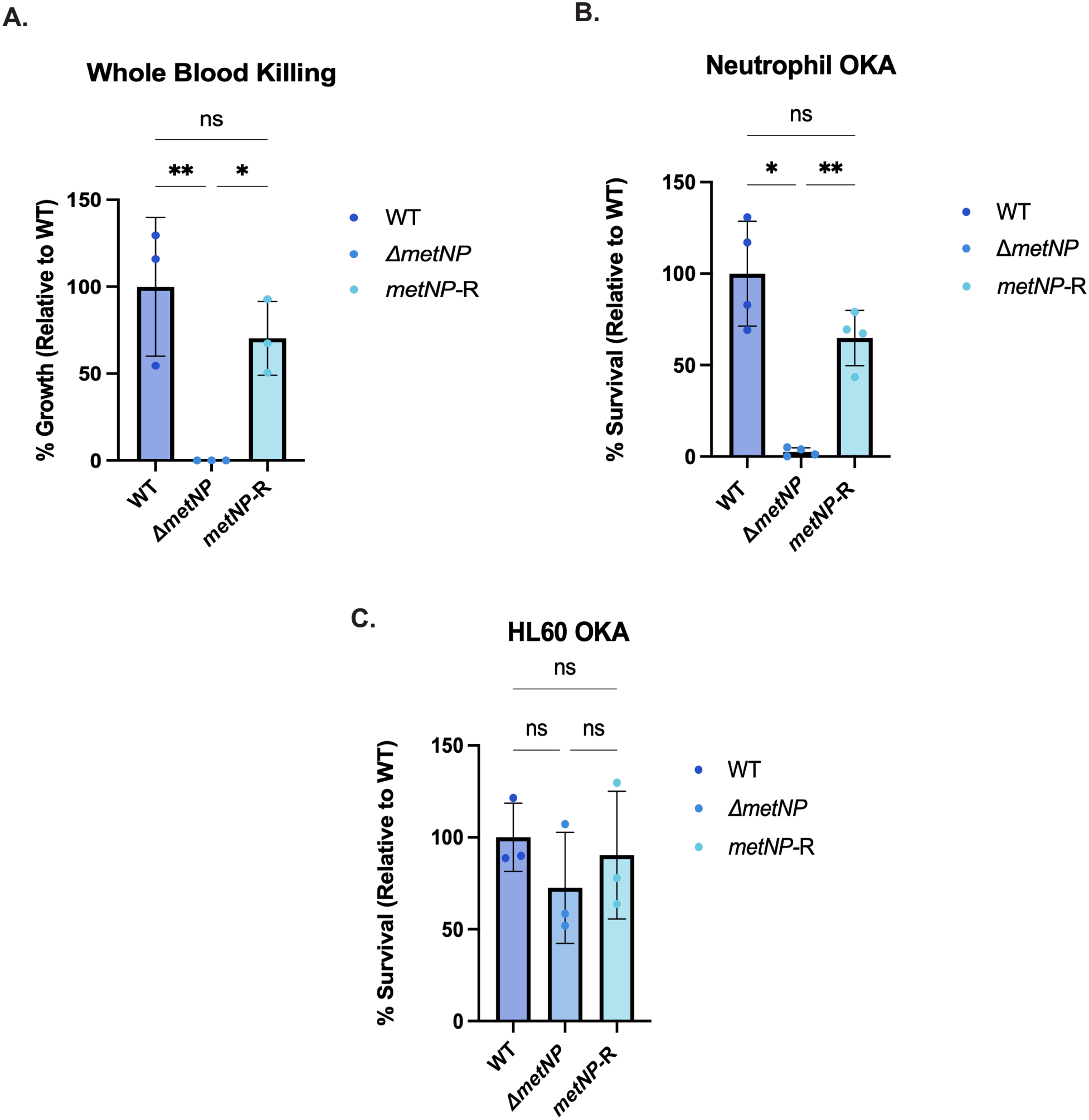
Δ*metNP* mutant is attenuated for survival in whole blood and opsonophagocytic killing. **A)** WT, Δ*metNP*, and *metNP-*R rescue strains were grown in THY until early log, washed with saline, and incubated in non-immune human blood for 3 h. **B,C)** WT, Δ*metNP*, and *metNP-*R strains were grown in THY until mid-log, opsonized in human serum, and exposed to **B)** human neutrophils or **C)** neutrophil-like HL60s at an MOI of 0.1 for 2 h. A one-way ANOVA with **A)** Tukey’s multiple comparison test and **B,C)** Dunnett’s T3 tests were performed to assess differences between strains; * p < 0.03, ** p < 0.002. Whole blood bactericidal assay was performed with one donor naive to M1T1 5448 infection. Neutrophil killing assays were performed with two different donors and all assays were completed with at least three biological replicates.

Considering that the serum was sufficient to enable Δ*metNP* survival and growth, we next focused on immune-mediated killing by neutrophils, as they are the primary facilitators of GAS immune clearance through phagocytosis and NETosis (33). Based on the complete killing of Δ*metNP* in whole blood (**Fig. 4A**), we hypothesized that Δ*metNP* would be cleared significantly during neutrophil opsonophagocytic challenge compared to WT and *metNP*-R rescue strains. To examine this, neutrophils were isolated from heparinized human donor blood and resuspended in RPMI. Bacterial strains were grown to mid-log in THY, opsonized in donor plasma for 30 min and seeded with neutrophils at an MOI of 0.1 for 2 h. To ensure Δ*metNP* growth, RPMI was supplemented with L-methionine (100 mg/L). We measured bacterial viability via CFUs for both non-phagocytosed and intracellular bacteria, normalizing survival to WT (**Fig. 4B**). Significantly reduced survival of Δ*metNP* compared to WT and *metNP*-R rescue strain confirmed the importance of *metQNP* for neutrophil survival.

Neutrophil granules are rich in microbicidal proteins such as cathelicidins (LL-37), and defensins (Human Neutrophil Peptides, HNP) that lyse microbes by permeabilizing their membranes (34, 35). To test if the Δ*metNP* mutant is more susceptible to antimicrobial peptide (AMP) killing, we grew the bacteria in mRPMI with 10% THY and treated the bacteria with 4 µM LL-37 (**Fig. S4B**) or HNP-2 (**Fig. S4C**) for 4 h and examined viability via CFU. The survivability of Δ*metNP* was only mildly reduced when treated with LL-37 compared to WT, however, no significant differences were observed when treated with HNP-2. This suggests that MetNP function may indirectly affect AMP neutralization and cleavage mechanisms such as streptococcal inhibitor of complement (SIC), SpeB, or ScpC (36–38).

### The MetQNP importer promotes resistance against phagocytic respiratory burst

During phagocytosis, neutrophils produce reactive oxygen species (ROS) such as super oxides (O_2_^-^), hydrogen peroxide (H_2_O_2_), reactive chlorine species (RCS) such as hypochlorous acid (HOCl), and reactive nitrogen species (RNS) like nitric oxide (39, 40). Differentiated neutrophil-like HL-60 cells are a model system for opsonophagocytic PMN killing assays (OKA), except they exhibit lower phagocytic activity and weaker respiratory burst (41), allowing assessment of these processes in killing. HL-60s were cultured in IMDM media and differentiated with all-trans retinoic acid (ATRA). Bacteria were prepared as described for the neutrophil killing assays with modifications. Commercially bought human serum was used for opsonization (**Fig. 4C**) and IMDM was also supplemented to 100 mg/L L-methionine to ensure Δ*metNP* survival. Surprisingly, Δ*metNP* exhibited similar survival as WT and the *metNP*-R rescue strain, which prompted us to suspect that Δ*metNP* is more susceptible to reactive non-radicals. To test this, we grew strains in THY to mid-log, exposed bacteria to 3 mM H_2_O_2_ for 20 min, and plated CFUs (**Fig. 5A**). We observed significant killing of Δ*metNP* (∼95%) compared to the WT strain (∼37%) relative to untreated controls. Next, we utilized sodium hypochlorite (NaOCl), a component of bleach, as a derivative of HOCl (42). Bacterial strains were exposed to 300 µM NaOCl for 20 min and CFUs were plated. Survivability trends were much more pronounced across all strains, with significant killing of Δ*metNP* (∼ 99%) compared to WT (∼ 96%) (**Fig. 5B**).

**Figure 5:**
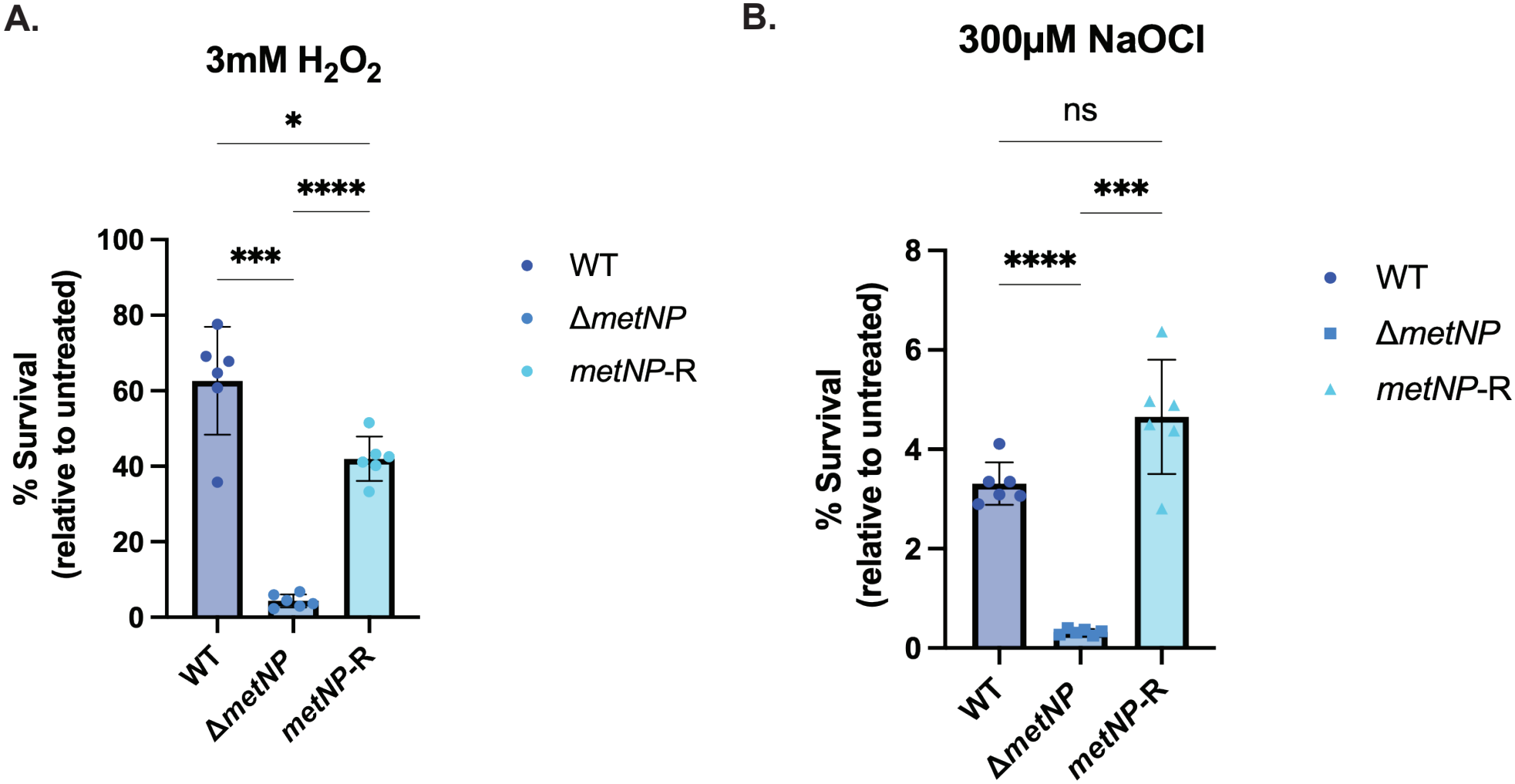
MetNP is important for resistance to reactive oxygen and chlorine species. WT, Δ*metNP*, and *metNP*-R strains were grown in THY to mid-log, washed in saline, and resuspended in PBS. Strains were then treated with either **A)** 3 mM H_2_O_2_ or **B)** 300 µM NaOCl for 20 min, vortexed, and drop plated to determine CFU for % survival. A Brown-Forsythe ANOVA with Dunnett’s T3 multiple comparison test was performed to evaluate differences between groups; * p < 0.03, *** p < 0.0002, **** p < 0.0001.

Methionine is a sulfur-containing amino acid that also serves as a sacrificial antioxidant, stabilizing proteins during oxidative stress (43). Free methionine and methionine residues in proteins are readily oxidized by ROS, RNS, and RCS from host immune cells to form methionine sulfoxide (MetSO) (44). In bacteria, this oxidation reaction is reduced back into methionine through intracellular methionine sulfoxide reductases MsrA, MsrB, and MsrAB (**Fig. S5A**). In a proinflammatory environment where nutrients are oxidized, GAS may import and detoxify these substrates intracellularly to maintain growth. To evaluate whether MetQNP utilizes methionine sulfoxide, we grew WT, the Δ*metNP* mutant, and the *metNP*-R rescue strain in mRPMI with DL-MetSO (100 mg/L) as the sole methionine source. While utilization for growth was not efficient, only WT and the *metNP*-R rescue could grow after 24 h (**Fig. S5BC**). However, it was unclear if this was due to an inability to import MetSO or due to a downstream effect to MsrAB activity. We next performed intrinsic tryptophan fluorescence spectroscopy using DL-MetSO as a binding candidate for MetQ. Due to optical artifacts in the 42 nM and 77 nM concentration replicates, these were excluded from downstream analysis for binding (**Fig. S5DE**). We observed an emission peak (λ_max_) red shift of 2 nm, indicating that the tryptophan residues transitioned into a more hydrophilic environment upon binding (**Fig. S5D)**. Using the same hybrid-saturation decay equation, the apparent K_D_ was determined to be 11.62 nM, suggesting high binding affinity to both enantiomers of MetSO (**Fig. S5E**). Collectively, these findings indicate that MetQNP may act as an import mechanism that mitigates reactive non-radical stress ultimately protecting GAS from immune-mediated killing.

### Disrupted methionine import significantly attenuates virulence during subcutaneous infection in mice

Because *metQNP* was also implicated as essential for fitness in our Tn-seq screen of soft tissue infection (14), we further explored its role in GAS pathogenesis using the same murine model of subcutaneous infection. Given lower circulating neutrophils in mice (∼10-25%) compared to humans (∼50-70%) (45), combined with normal growth of the *ΔmetNP* mutant in C medium (**Fig. S1B**) and its susceptibility to reactive non-radicals (**Fig. 5**), we hypothesized that Δ*metNP*-infected mice would exhibit local persistence but attenuated dissemination into the bloodstream. CD-1 mice were infected subcutaneously at sub-lethal doses (2 x 10^7^ CFU) (**Fig. 6A**) and lethal doses (2 x 10^8^ CFU) (**Fig. 6B**) and monitored for signs of morbidity over 7 d. After 48 h post infection, skin lesions were also measured. We observed that at sublethal doses, Δ*metNP*-infected mice did not have any skin lesions and exhibited no signs of morbidity compared to their WT and *metNP*-R rescue counterparts (**Fig. 6A**). At lethal doses, Δ*metNP*-infected mice developed skin lesions that were still reduced compared to WT and *metNP*-R (**Fig. 6B**), but showed no mortality unlike their WT and *metNP*-R counterparts (**Fig. 6C**). These data show that the Δ*metNP* mutant has significantly reduced virulence during soft tissue infection at both sub-lethal and lethal doses.

**Figure 6:**
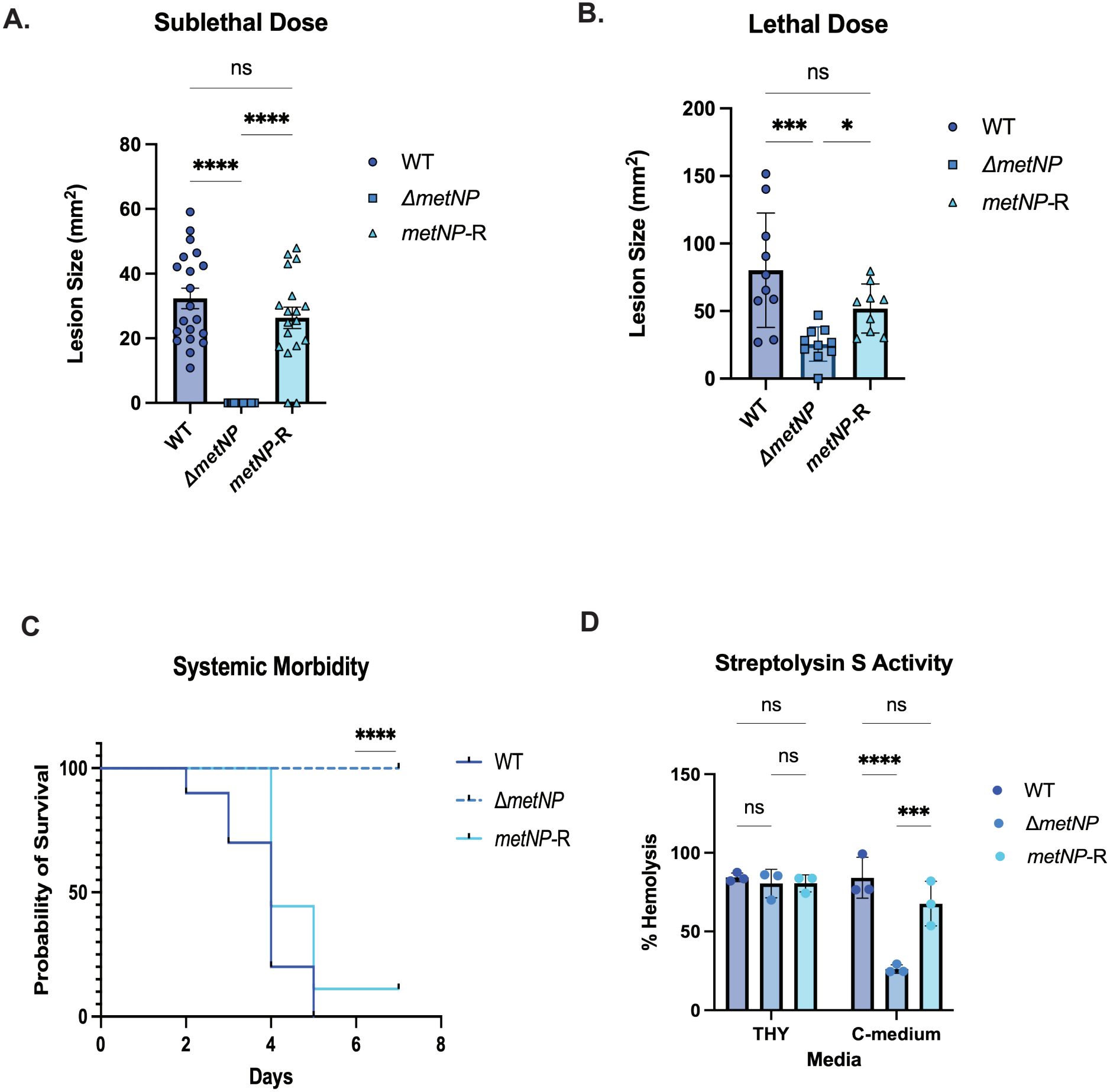
The Δ*metNP* mutant is attenuated for subcutaneous infection and showed reduced SLS activity. CD1 female mice were infected subcutaneously with WT, Δ*metNP*, and *metNP*-R rescue strains at a **A)** sublethal 2 x 10^7^ CFU or **B)** lethal 2 x 10^8^ CFU dose. Necrotic lesions were measured 48 h post infection with a caliper and Image J software. A Kruskal-Wallis test with Dunn’s multiple comparison test was performed to evaluate differences between groups; * p < 0.03, *** p < 0.0002, **** p < 0.0001. **C)** Mice infected subcutaneously with a lethal dose of GAS strains were monitored over 7 d for systemic morbidity. Survival differences were analyzed using a log-rank test; **** p < 0.0001. **D)** WT, Δ*metNP*, and *metNP*-R rescue strains grown in THY or C-medium with 10% horse serum were diluted in saline and incubated with sheep RBCs for 1 h. RBCs were pelleted and supernatants were measured at 541 nm to determine hemoglobin release as a measure of SLS activity. A Two-way ANOVA with a Šidák multiple comparisons test was performed; *** p < 0.0002, **** p < 0.0001.

### *metNP* deletion diminishes streptolysin S hemolytic activity

GAS utilizes Streptolysin S (SLS) and Streptolysin O (SLO) to lyse and degrade host tissues, keratinocytes, neutrophils, and red blood cells, making them a key virulence factor at all levels of infection (46–48). Considering the lack of lesion formation and attenuated mortality in Δ*metNP*-infected mice, we measured cytotoxic activity in Δ*metNP* focusing on streptolysins. GAS strains were grown to early stationary phase in either THY or C medium and exposed to sheep defibrinated red blood cells (RBCs) for 1 h. Absorbance of lysed RBC membranes was measured at OD_541_ for heme released from RBCs and graphed as percent hemolysis. To inactivate SLO activity, GAS strains were grown in 10% horse serum. We observed no significant differences in Δ*metNP* SLS activity in THY (**Fig. 6D**); however, a significant drop in SLS activity was observed for the Δ*metNP* mutant in low glucose, high peptide C medium, compared to WT and *metNP-R* rescue (**Fig. 6D**). Since SLS is responsible for high bacterial burden in the skin (49) via inhibition of neutrophil recruitment (50), these results suggest that attenuation of the Δ*metNP* in mice is due in part to increased neutrophil recruitment to the soft tissue and rapid clearance relative to WT and *metNP*-R strains.

## DISCUSSION

In this study, we validated that the MetQNP transporter imports methionine in GAS and plays a major role in pathophysiology. Our results reveal that methionine-limiting conditions (mRPMI) inhibit the growth of the *ΔmetNP* mutant (**Fig. 1A**) and induces expression of the *metQNP* operon (**Fig. 2A**). We demonstrated that the MetQ substrate binding protein binds both L- and D-methionine enantiomers and that deleting *metNP* reduces the rate of ^14^C-methionine uptake **(Fig 3, Fig S3),** confirming methionine import through MetQNP in GAS. *Ex vivo* studies showed that MetNP is needed for survival in whole human blood (**Fig. 4**), resistance to human neutrophil killing, and oxidative stress (**Fig. 5**). Lack of MetNP function led to attenuation during murine soft tissue infection and a reduction in SLS activity (**Fig. 6**). We concluded that the MetQNP transporter is required for GAS to obtain the important amino acid methionine for survival against immune-mediated oxidative stress and virulence during acute and systemic disease.

### Acquisition of methionine enantiomers

Based on COG and InterPro classifications, the GAS MetQNP transporter is predicted to import D-methionine. In methionine-limiting mRPMI medium (15 mg/L methionine), we observed a significant growth defect of Δ*metNP* (**Fig. 1A**) that was also observed when D-methionine was added (100 mg/L) as the sole methionine source (**Fig. 1D**). In contrast, adding L-methionine (100 mg/L) partially rescued growth of Δ*metNP* (**Fig. 1E**), suggesting that MetQNP is the primary transporter for D-methionine, whereas L-methionine can be imported with a lower affinity via other transporters such as the branch chain amino acid permeases (BcaP and BraB) (51, 52) or the peptide transporters (Opp and Dpp). Additionally, the MetQ-His SBP exhibited binding promiscuity for both L- and D-methionine enantiomers (**Fig. 3**), with a higher affinity to L-methionine, consistent with previous findings in *S. pneumoniae* and *N. meningitidis* (20, 53). DSF demonstrated increased MetQ thermal stability in the presence of L- and D-methionine **(Fig 3AB),** while blue shifts in the λ_max_ of the intrinsic tryptophan fluorescence revealed an increase in local hydrophobicity during titrations (**Fig 3C, Fig S3C)**. Taken together, these findings suggest a “Venus flytrap” enclosure mechanism around the hydrophobic methionine side chain, which likely caused fluorescence attenuation at high substrate concentrations due to MetQ aggregation within the microenvironment.

L-amino acids are the preferential and dominant form across prokaryotes and eukaryotes. In contrast, D-amino acids are non-proteinogenic, though they can act as regulatory molecules and serve a role in catabolism (54, 55). In *S. aureus*, *B. subtilis*, and *E. faecalis*, D-methionine can be incorporated into the cell wall during stress conditions (56, 57). While GAS preferentially imports L-methionine, it may utilize D-methionine from muropeptides to compete for limited nutrients in polymicrobial environments like the skin or pharynx. Synthesis of D-amino acids is often facilitated by racemases (58). Although GAS does not have a known annotated methionine racemase in its genome, it does have a pyridoxal phosphate-dependent aminotransferase that shares ∼50% sequence similarity with the leucine-methionine racemase in *T. kodakarensis* and other *Thermococcus* species (59). Methionine also has a moderate frequency of spontaneous racemization (55). Potential enzyme-mediated or spontaneous racemase activity could permit GAS to convert D-methionine into available L-methionine for certain biological processes.

### Regulation of the *metQNP* operon

A previous study utilized a combination of differential and strand-specific RNA-sequencing to determine operon organization in M1 GAS (17). By leveraging this dataset, we mapped the core promoter elements in the vicinity of *metQNP*. We identified promoters exclusively upstream of the *gshT* glutathione SBP (Spy_0270), the *metQ* SBP (Spy_0271), and *braB* (Spy_0274) permease, demonstrating that the *metQNP* (Spy_271-273) genes were arranged in a single operon (**Fig. 2A**). While mapping the promoter region of *metQ*, we also identified a putative MET box 38 bp upstream of the -35 promoter element (**Fig. 2A**). This putative MET box shared 94% sequence identity with the MET box upstream of *metQ* in *S. mutans* and was identified as a MtaR (also known as MetR and CpsY) binding site for *metQ* by RegPrecise, indicating potential CpsY involvement in *metQNP* regulation. Additionally, when we modeled CpsY binding with the putative MET box region in AlphaFold, the ipTM and pTM template modeling scored 0.86 and 0.88 indicating confident high-quality binding predictions (**Fig. S2A**).

When we assessed a *ΔcpsY* mutant of GAS M1T1 5448 in methionine limiting conditions, we found that CpsY acted as a transcriptional activator for *metQNP* expression (**Fig. 2CD**), consistent with findings in *S. mutans* (25), *S. agalactiae* (22), and *S. iniae* (24). Although GAS utilizes D-methionine for growth, our RT-qPCR analysis revealed that *metQNP* expression is driven by L-methionine starvation (**Fig. 2A**). This L-methionine-dependent response is likely due to the internal homocysteine pool that acts as the co-inducer for CpsY (25, 60, 61), where homocysteine is found in the L-configuration and is generated from the SAM pathway via L-methionine.

### MetQNP role in immune-mediated killing and oxidative stress resistance

Several high throughput transposon mutant library screens have implicated MetQNP as crucial for fitness across multiple host environments, including murine soft tissue (14), human blood (13), and non-human primate throat and muscle (15, 16). In line with this, our unpublished Tn-seq screen for GAS genes essential for *ex vivo* neutrophil survival also identified the *metQNP* operon (data not shown). Our findings here confirmed the importance of MetQNP in neutrophil resistance, where the Δ*metNP* mutant was significantly reduced in survival compared to WT and the *metNP-*R rescue (**Fig. 4B**). This phenotype was also observed in *S. suis* and *N. gonorrhoeae*, where Δ*metQ* SBP mutants were more susceptible to murine (21) and human macrophages as well as to monocyte killing (62). These findings highlight a conserved role for MetQNP in resisting immune-mediated killing across bacterial species.

Innate defense cells (*e.g.*, neutrophils and macrophages) mainly facilitate bacterial clearance through oxidative damage induced in the phagolysosome (34, 63). When we exposed Δ*metNP* to ROS and RCS stress (**Fig. 5**), we observed limited survival compared to the WT and *metNP*-R rescue strains, implicating MetQNP in redox homeostasis. Methionine residues in proteins are especially vulnerable to oxidation by multiple forms of ROS and RCS, forming MetSO (64–66). To maintain redox balance, GAS relies on multiple antioxidant systems, notably the intracellular methionine sulfoxide reductases MsrAB, which reduce MetSO back into methionine. When we grew GAS with MetSO as the sole methionine source, we only observed growth from the WT and *metNP-*R strains (**Fig. S5BC**). Furthermore, intrinsic tryptophan fluorescence revealed a red λ_max_ shift consistent with binding to the hydrophilic MetSO side chain, indicating that MetQ binds MetSO with high affinity (**Fig. S5DE**) and that alternative methionine importers have no affinity for MetSO. The increased sensitivity of the Δ*metNP* mutant to oxidative killing suggests that without MetSO import, internal methionine pools can’t replenish leading to stalled growth, disrupted redox recycling, and ultimately death. MsrAB could also be impacted as metabolic stress increases, further attenuating overall antioxidant activity in GAS. Additionally, microarray and RT-qPCR analyses in GAS (67) and *S. suis* (68) revealed that *metNP* was upregulated in Δ*perR* mutants after H_2_O_2_ challenge. In the GAS 5448 genome, a PerR box consensus sequence (NTANAANNATTNTAN) was found within the coding region of *metP*, suggesting that PerR may act as an intragenic repressor for *metQNP*. During oxidative stress, GAS likely upregulates MetQNP to import methionine as an antioxidant, further implicating MetQNP in redox homeostasis.

### MetQNP transport and its impact on virulence

MetQNP was found to be important for fitness in the subcutaneous tissue of mice (14). When we infected CD-1 mice subcutaneously with sublethal doses, we observed that the Δ*metNP* mutant-infected mice did not form lesions compared to mice infected with WT and the *metNP*-R rescue (**Fig. 6A**). However, when mice were infected with lethal doses, Δ*metNP-*infected mice formed lesions, albeit smaller than WT, but exhibited attenuated morbidity and rapid recovery (**Fig. 6BD**). Due to the lesion phenotype, we investigated whether cytolytic streptolysins that GAS utilizes to disseminate through tissue were reduced in the *ΔmetNP* mutant. We observed decreased SLS activity in the Δ*metNP* mutant (**Fig. 6C**) providing a link between MetQNP transport and virulence. GAS expresses SLS in response to different metabolic sensors and quorum sensing molecules. MetQNP could impact SLS through SAM-dependent AI-2 quorum sensing or through metabolic sensing via global virulence regulators like FasBCAX. Further studies would be needed to investigate these connections.

Given that GAS lacks methionine biosynthesis machinery, MetQNP transport directly impacts the SAM pathway, indirectly implicating it in DNA synthesis, gene expression, 1C folate metabolism, and virulence. In GAS, imported methionine is converted into SAM by the MetK SAM synthetase. SAM is converted into S-adenosyl homocysteine (SAH), which is processed into S-Ribosyl L-Homocysteine (SRH) by the Pfs nucleosidase. SRH is subsequently cleaved by the LuxS lyase into homocysteine and DPD, the signaling molecule for the AI-2 quorum sensing system. Supporting this metabolic link, STRING analysis shows that MetQNP is co-expressed with MetK. Furthermore, MetK forms a complex co-expression and protein-protein interaction network with other SAM cycle enzymes (MetC, Pfs, LuxS) as well as 1C folate and purine synthesis enzymes (FolD, Fhs, PurF). This network appears highly active during infection where in environments such as the phagolysosome, GAS upregulates *metK*, indicating a coordinated induction of MetQNP and SAM enzymes during immune-mediated challenge (69).

Collectively, these relationships support a hypothesis for the attenuation of the Δ*metNP* mutant to guide future studies. In methionine-limiting environments, GAS normally induces the expression of *metQNP* and SAM pathway genes. However, without the MetNP transporter, methionine import is disrupted resulting in intracellular methionine and SAM starvation. This SAM starvation creates scarcity amongst 1C folate intermediates, likely stalling purine synthesis and DNA replication. Simultaneously, SAM depletion also shifts the methylation index, altering virulence gene expression. This dysregulation is further compounded by decreased DPD generation, which depresses the AI-2 quorum sensing and disrupts cell-cell communication. This metabolic dysregulation is exacerbated by internal redox stress, as the Δ*metNP* mutant lacks an abundant methionine pool to serve as a sacrificial antioxidant. Trapped in this depletion state, the Δ*metNP* mutant becomes severely attenuated and is readily cleared by host immune cells.

## MATERIALS AND METHODS

### Bacterial strains and media

All strains utilized in this study are outlined in (**Table 1**). The GAS strain M1T1 5448 was isolated from a patient with an invasive GAS infection and served as the WT parental strain (70). GAS strains were commonly cultured on tryptic soy agar (TSA) + 5% sheep blood (BD Bioscience). GAS strains were grown without shaking in Todd Hewitt broth (Alpha Bioscience) supplemented with 0.2% Yeast extract (THY) in sealed tubes. Growth assays were also performed using low glucose C medium (71), chemically defined medium (CDM-1, Alpha Bioscience) (72), and a modified RPMI (mRPMI). mRPMI consisted of RPMI without phenol red or RPMI without L-methionine (Gibco) supplemented with 50 mM HEPES, 1X BME vitamins, 25 mg/mL guanine, 25 mg/mL uracil, and 5 mg/mL adenine (Sigma, Fisher Scientific) to support GAS growth. *Escherichia coli (E. coli)* strain DH5α (NEB) was used for cloning procedures. *E. coli* strain C41[DE3] was used for the overexpression of epitope-tagged MetQ protein (73). *E*. coli was grown in Luria-Bertani LB broth (Fisher) for plasmid cloning and protein expression was induced using either ZYP-5052 autoinduction media (73) or through addition of IPTG to LB. Spectinomycin (100 µg/mL GAS and *E. coli*) and ampicillin (100 µg/mL *E. coli*) was used for plasmid maintenance.

**Table 1:**
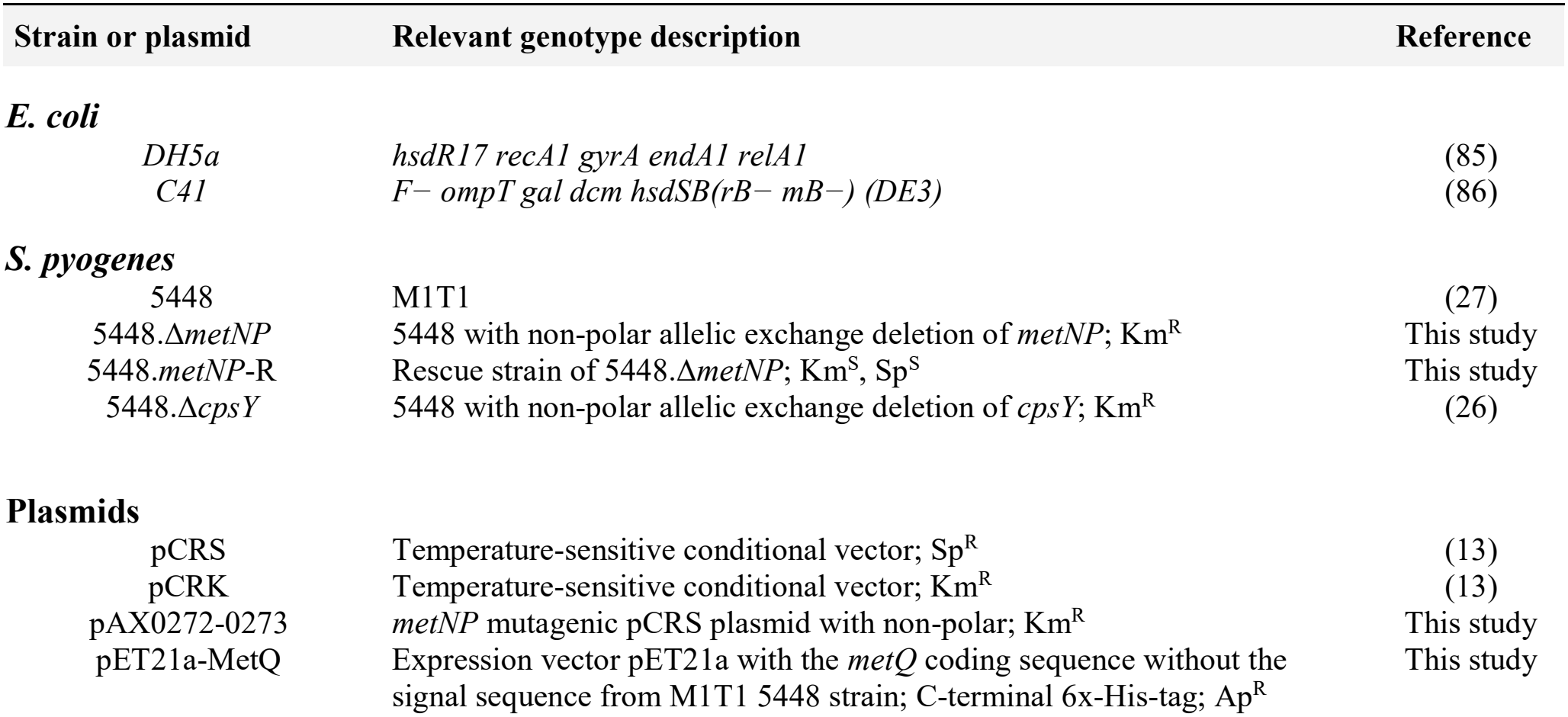
Bacterial strains and plasmids.

| **Strain or plasmid** | **Relevant genotype description** | **Reference** |
|---|---|---|
| ***E. coli*** |  |  |
| *DH5a* | *hsdR17 recA1 gyrA endA1 relA1* | (85) |
| *C41* | *F− ompT gal dcm hsdSB(rB− mB−) (DE3)* | (86) |
| ***S. pyogenes*** |  |  |
| 5448 | M1T1 | (27) |
| 5448.Δ*metNP* | 5448 with non-polar allelic exchange deletion of *metNP*; Km<sup>R</sup> | This study |
| 5448.*metNP*-R | Rescue strain of 5448.Δ*metNP*; Km<sup>S</sup>, Sp<sup>S</sup> | This study |
| 5448.Δ*cpsY* | 5448 with non-polar allelic exchange deletion of *cpsY*; Km<sup>R</sup> | (26) |
| **Plasmids** |  |  |
| pCRS | Temperature-sensitive conditional vector; Sp<sup>R</sup> | (13) |
| pCRK | Temperature-sensitive conditional vector; Km<sup>R</sup> | (13) |
| pAX0272-0273 | *metNP* mutagenic pCRS plasmid with non-polar; Km<sup>R</sup> | This study |
| pET21a-MetQ | Expression vector pET21a with the *metQ* coding sequence without the signal sequence from M1T1 5448 strain; C-terminal 6x-His-tag; Ap<sup>R</sup> | This study |

### DNA manipulations

Plasmid DNA was isolated from *E. coli* using the Wizard Plus SV miniprep system (Promega). DNA fragments were gel purified from agarose using the Wizard SV gel and PCR clean-up system (Promega). PCR for cloning and generating probes was performed using the high-fidelity Pfx (Thermo Scientific) or Q5 (NEB) enzymes according to the manufacturer’s protocol. Sanger DNA sequencing was done by Genewiz from Azenta Life Sciences. Genomic DNA (gDNA) was extracted from GAS using the MasterPure Complete DNA and RNA purification kit for Gram-positive bacteria (Epicentre). Whole genome sequencing to assess mutant strains was done either using Illumina technology at SeqCenter or using Oxford Nanopore technology at Plasmidsaurus. Restriction enzymes, Antarctic phosphatase for dephosphorylation and T4 DNA Ligase (NEB) were used following standard protocols.

### Construction of nonpolar Δ*metNP* deletion mutant and rescue strain

A nonpolar deletion mutant of *metNP* (*ΔmetNP*) was generated in GAS strain M1T1 5448 by replacing the *metNP* genes with a promoterless *aphA3* kanamycin-resistance marker using allelic exchange as previously described (74). To generate the Δ*metNP* allelic exchange construct, flanking DNA fragments were amplified with primers oAX0272.1, oAx0272.2 (5’ homology) and oAX0273.3, oAX0273.4 (3’ homology) (**Table 2**). Fragments were joined in-frame via overlap extension (SOE) PCR to the *aphA3* cassette and ligated into BamHI-digested pCRS (13) to produce pAX0272-0273 (**Table 1**), which was used to generate the GAS mutant strain 5448.Δ*metNP* (**Table 1**).

**Table 2:**
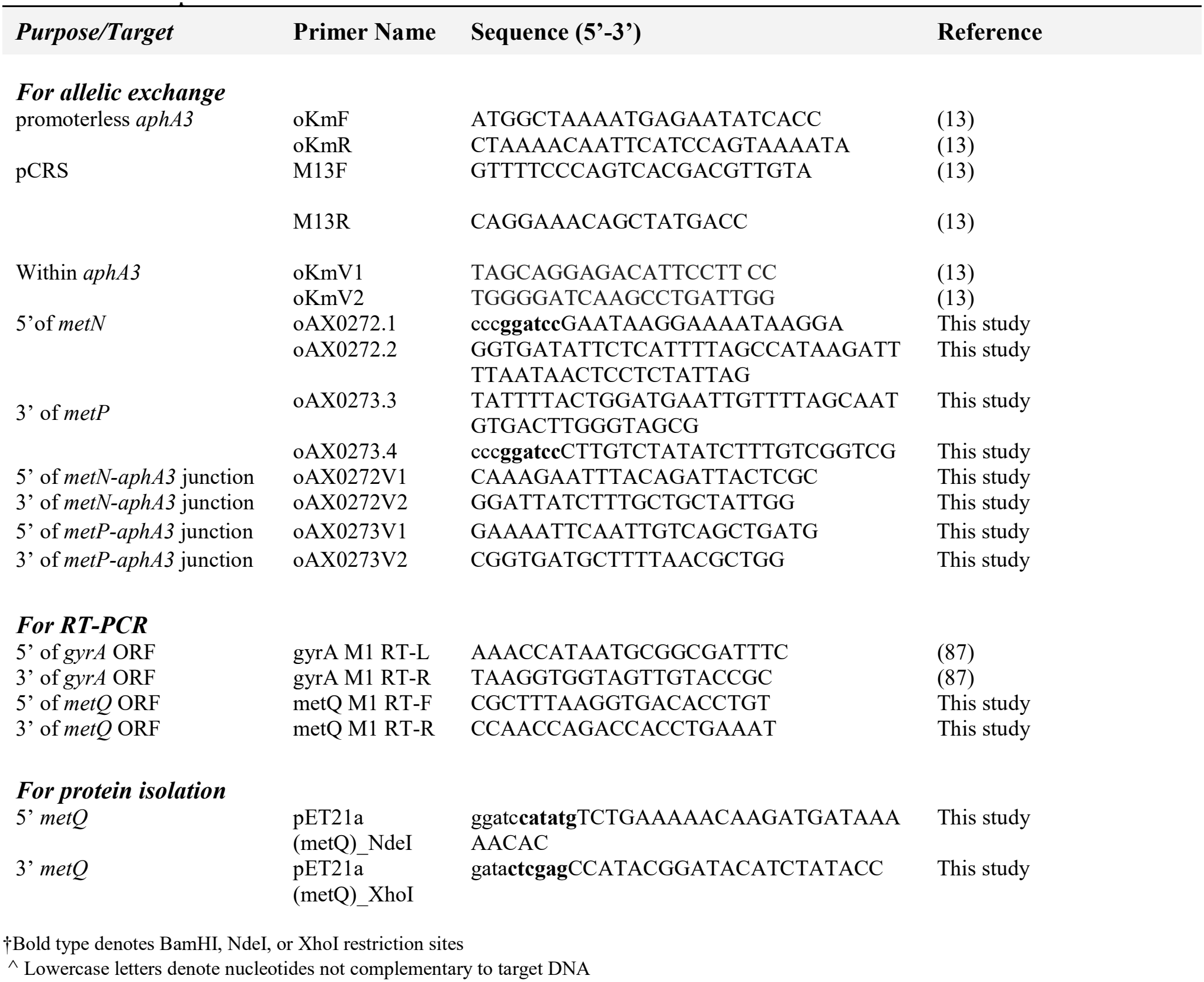
PCR primers.

GAS 5448 was transformed with pAX0272-0273 (**Table 1**) at the replication-permissive temperature of 30°C with selection for the plasmid (spectinomycin 100 µg/mL) and the mutation (kanamycin 300 µg/mL), and then grown at the non-replication-permissive temperature of 37°C (Km-resistant) to select for integrants via homologous recombination. Resulting merodiploid strains were passaged at 30°C and plated at 37°C (Km 300) prior to screen for allelic exchange Δ*metNP* mutants (Sp-sensitive, Km-resistant).

A Δ*metNP* rescue strain was produced during the allelic exchange process upon reversion of the merodiploid to the antibiotic-sensitive WT 5448 genotype. Strains were verified by PCR, with targeted amplification using verification primers oAX (**Table 2**) to confirm the absence of the *aphA3* cassette and the presence of the WT *metNP* gene via Sanger sequencing (Genewiz). The *ΔmetNP* mutant and rescue strain was then subjected to whole genome sequencing by Oxford Nanopore (Plasmidsaurus) to rule out off-site mutations.

### RNA isolation

RNA isolation for RT-qPCR was performed as described previously (75). Briefly, WT bacteria was grown to mid-log OD_600_ ∼ 0.3 in THY and shocked in mRPMI either with L-methionine, D-methionine, or without methionine for 2 h. Cells were centrifuged, and pellets were frozen at −80°C until isolation. Frozen cell pellets were resuspended in 700 µL of TRI Reagent (Zymo Research) and 200 µL of acid-washed glass beads (Sigma). Cells were disrupted by vortexing for 5 min. The RNA was then isolated with the Direct-Zol RNA Mini-Prep Plus kit (Zymo Research) following manufacturers specifications. RNA was then DNase treated with the two-step treatment of the TURBO DNA free kit (Invitrogen) to remove residual gDNA. RNA was quantified on a Nanodrop 8000 spectrophotometer (Thermo Scientific).

### RT-qPCR

RT-qPCR was performed on 25 ng total RNA isolated as described above with the Luna Universal One-Step RT-qPCR Kit (NEB) per manufacturer’s protocol using either a Roche Light Cycler 380 or Biorad CX96 thermocycler. qPCR primers (**Table 2**) were designed using Primer-BLAST (76). Expression of WT *metQ* during growth in mRPMI supplemented with L- or D-methionine are reported as the fold-change using the −Δ*C*′*T* method (77) relative to WT *metQ* levels in mRPMI without methionine (Gibco). Results for the expression of *metQ* are reported as the fold-change using the −ΔΔ*CT* method (77) comparing the presence of L- or D-methionine to the absence of methionine relative to the expression of *gyrA* (internal control). Each biological replicate (*n* = 3) was run in technical duplicates whose *C_T_* values were averaged after RT-qPCR. Significance was determined using a two-way ANOVA with Geisser-Greenhouse correction and an uncorrected Fisher’s LSD test for multiple comparisons.

### Protein expression and purification

To express an epitope-tagged MetQ-His for purification, *E. coli* C41[DE3] carrying pET21a-*metQ* was grown in ZYP-5052 autoinduction medium for ∼52 h at 30°C shaking at 250 rpm (73). For IPTG induction, *E. coli* was grown in LB until OD_600_ ∼0.4, then 1 mM of IPTG was added, followed by incubation at 37°C shaking at 250 rpm for 4 h. After growth, *E. coli* was pelleted by centrifugation and washed in sodium phosphate buffer (NaPi), pH 7.4. *E. coli* pellets were washed and frozen at −80°C until used. To lyse and purify, pellets were resuspended in 50 mL of buffer A (20 mM NaPi, 20 mM imidazole, 500 mM NaCl, pH 7.4) and lysozyme (1 mg/mL) and 1x protease inhibitors (Thermo) were added. After incubation on ice for 30 min, the suspension was sonicated with a Branson Sonifier 450 with a tapered microtip at 50% duty five times for 1 min with 3 min rests on ice in between. The insoluble material was pelleted by centrifugation at 20,000 × *g* for 30 min and the supernatant was clarified further by centrifuging at 20,000 × *g* for an additional 20 min, then 15 min twice. Two ml of NiNTA resin slurry (Invitrogen) was added to a 15 mL conical and the beads were allowed to settle. The storage buffer was removed, and the resin was washed once in buffer A (5 mL). The lysate was incubated with the resin for 1 h at 4°C with rocking, then the lysate/resin mixture was added to an Econo-Column (Bio-Rad). The flow-through was collected, and the column was washed with 25 mL of buffer B1 (50 mM NaPi, 300 mM NaCl, 20 mM imidazole pH 8.0). 25 mL of buffer B2 (50 mM NaPi, 300 mM NaCl, 70 mM imidazole pH 8.0) was then added at a rate of 1 mL/min. To elute the protein, 10 mL of buffer C was added (50 mM NaPi, 300 mM NaCl, 250 mM imidazole pH 8.0) and 1 mL fractions collected. Fractions were assessed by SDS-PAGE with Simply Blue SafeStain (Invitrogen) and those containing MetQ-His were pooled and dialyzed using a 10-kDa molecular weight cutoff (MWCO) Slide-A-Lyzer (Thermo) into sodium phosphate buffer, pH 8.0, 10% glycerol, and 1 mM EDTA. Dialyzed protein was concentrated with a 10 kDa MWCO Amicon Ultra filter (Sigma), and concentration determined using the protein assay reagent (Bio-Rad).

### Differential Scanning Fluorimetry (DSF)

Purified MetQ-His (1µM) was combined with 5X SYPRO Orange (Invitrogen) and 20 mM of each amino acid substrate (Sigma). Protein unfolding was monitored by fluorescence using SYPRO Orange and the thermal denaturation curve was measured on a Biorad CFX96 PCR detection system, and melting temperatures were determined as described (31) and melting temperatures were determined using the first derivative of the curve.

### Intrinsic Tryptophan Fluorescence Spectroscopy

To assess amino acid binding to MetQ-His, tryptophan fluorescence spectroscopy was performed as previously described with some modifications (78). Spectroscopy was done with a SpectraMax iD3 plate reader (Molecular Devices) using black UV-compatible 96-well plates (Greiner). The plate was excited at a wavelength of 280 nm and an emission spectrum between 320 nm to 450 nm was collected. Purified MetQ-His protein (50 nM) was combined with differing concentrations of methionine substrates (Sigma) and incubated for 10 min at RT°C with 300 rpm shaking before fluorescence reading. Protein binding was monitored by fluorescence of internal MetQ tryptophan residues. All raw RLU data was corrected for background fluorescence and baseline drift (at 449 nm). To calculate the equilibrium disassociation constant (K_D_), the RLUs at the emission peak wavelength (λ_max_) across substrate concentrations were used to measure the change in fluorescence (ΔFluorescence). ΔFluorescence values were plotted to a non-liner curve using a hybrid saturation-decay model which describes a binding event coupled with a concentration-dependent exponential signal decay (quenching):

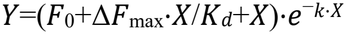

where Y is the observed fluorescence at ligand concentration X, X is the concentration of methionine substrate, F_0_ is the initial fluorescence when no substrate is present (MetQ-His alone), Δ*F*_max_ is the maximum increase in fluorescence caused by binding at full saturation before accounting for quenching, K_D_ is the concentration of X required to achieve half-maximal binding (1/2 * Δ*F*_max_), e (exponential decay) is the secondary, concentration-dependent loss of fluorescence across the titration and k (decay constant) is how steeply the signal drops off as X increases. This model was used to account for fluorescent quenching observed at higher titrations of substrate added to MetQ-His protein.

### Radioactive Uptake

Radioactive uptake assays were performed as previously described with modifications (20) GAS strains were grown in THY to mid-late log (OD_600_ ∼0.650), washed 3 times in saline, resuspended in PBS and normalized to an OD_600_ between 0.220-0.240. Uptake of methionine was determined in 1 mL reactions with 50 µM of L-methionine and 1.5 µM ^14^ C L-methionine (American Radiolabeled Chemicals). After pipet mixing, 150 µL was removed immediately (T_0_) and after 5 min (T_5_) and pipetted onto Whatman 1 paper and vacuum filtered through a 0.22 µm PES membrane. Whatman paper filters were washed 3 times with 1 mL of PBS, placed into scintillation vials with 5 mL of EcoLite scintillation cocktail (MP Biomedicals), and disintegrations per minute (DPM) was determined using a scintillation counter (Beckman Coulter). The rate of radioactive uptake was determined by calculating DPM/min by measuring the slope between T_0_ and T_5._

### Lancefield bactericidal assay

All blood donations were approved by the University of Maryland Institutional Review Board (IRB) (protocol 10-0735) with written informed consent from donors and records archived. To monitor GAS survival in whole human blood, a Lancefield bactericidal assay was performed as previously described (79). Briefly, human whole blood was collected in heparinized tubes (BD). GAS was grown to early exponential phase (OD_600_ ∼ 0.1) and serially diluted in saline. Fifty microliters of a 10^−4^ dilution were used to inoculate 500 μl of fresh whole human blood and then incubated with rotating at 37°C. After 3 h of growth in whole human blood, cultures were serially diluted and plated on THY agar. The multiplication factor (MF) was determined by dividing the CFU obtained after growth in blood by the initial CFU inoculum. Data then are presented as percent growth in blood using the following formula: percent growth = (MF of mutant/MF of WT) × 100. Significance was determined using an ordinary one-way ANOVA with a Tukey’s multiple comparisons test.

### Growth in human serum

GAS survival was assessed as follows: overnight bacterial cultures grown in THY were vortexed for 10 min and diluted 1:20 in mRPMI + 50% human serum or heat-inactivated human serum (Sigma). Samples were taken at t = 0 and every 2 h, serially diluted 10^0^ to 10^−5^ and drop-plated onto square THY agar plates. After overnight incubation at 37°C in 5% CO_2_, CFUs were counted, and CFU/mL was calculated.

### LL-37 and HNP-2 Antimicrobial Peptide Killing

The antimicrobial peptide killing assays were performed as previously described (80). All incubations occurred at 37°C + 5% CO_2_. 10 mL of GAS cultures were grown static to stationary phase overnight in 15 mL conical tubes. Overnight cultures were vortexed thoroughly and diluted 1:100 into saline. For each biological replicate, two tubes were set up, one as a control and one as experimental: 2.5 µL of diluted GAS was added to 247.5 µL RPMI +10% THY and incubated for 2 h. After this primary incubation, 4 µM of LL-37 or HNP-2 was added to the experimental sample, and an equivalent volume of water was added to the control sample and incubated for 4 h at 37°C + 5% CO_2_. Tubes were then vortexed for 5 min to help break GAS chains, and dilutions were drop plated onto square THY agar plates. The next day, CFUs were counted and calculated as a percent of survival relative to WT survival, compared with the non-LL-37 control tubes.

### Neutrophil (PMN) isolation and HL-60 culture preparation

Neutrophils (polymorphonuclear leukocytes, PMNs) were isolated from the heparinized blood of volunteer donors using Polymorphprep (Proteogenix) per the manufacturer’s instructions. Contaminating red blood cells were removed by treatment with red blood cell lysis solution (Thermo) and washing with Dulbecco’s modified PBS (HyClone). Isolated PMNs were maintained in RPMI 1640 cell culture medium (HyClone) supplemented with 2.05 mM L-glutamine and 20% plasma from donor blood for the duration of the assay.

HL-60 cells (ATCC #CCL-240) were maintained as described elsewhere (81). Briefly, HL-60 cells line were cultured in RPMI 1640 medium supplemented with 2.05 mM L-glutamine and 10% FBS (HyClone) or Iscove’s Modified Dulbecco Medium (ATCC) supplemented with 20% FBS (HyClone). Low-passage HL-60 cells were differentiated into neutrophil-like cells for opsonophagocytic killing assays by supplementing culture medium with 1 μM all-trans retinoic acid (ATRA) in dimethyl sulfoxide (DMSO; 3-mg mL^−1^ stock solution). PMNs and HL-60 cells were maintained at 37°C in 5% CO_2_.

### Opsonophagocytic Killing Assays

Isolated PMNs or differentiated HL-60 cells were seeded at a density of 10^6^ mL^−1^ in 24-well plates with RPMI 1640 medium supplemented with 2.05 mM L-glutamine or IMDM. Bacterial strains from overnight cultures were diluted into fresh THY and grown to mid-log phase (OD_600_ ∼ 0.4). For opsonophagocytic killing assays, bacteria were opsonized prior to phagocyte challenge by suspension in donor plasma or commercially-bought human serum for 30 min at 37°C. Bacteria were then added by centrifugation (500 × *g* for 5 min in a Sorvall 6445 rotor) to seeded phagocytes to a multiplicity of infection (MOI) of 0.1 at a final volume of 1 mL of RPMI 1640 medium (HyClone), 2.05 mM L-glutamine of IMDM (ATCC) plus 20% donor plasma or human serum (Sigma). Phagocyte-challenged bacteria were incubated at 37°C in 5% CO_2_ for 2 h.

Following incubation, viable GAS was harvested by collecting well supernatants as well as neutrophils or differentiated HL-60s. Phagocytes were immediately lysed by resuspension in sterile H_2_O and the intracellular contents pelleted and recombined with corresponding well supernatants for plating on THY agar to obtain total viable bacterial counts after overnight incubation at 37°C in 5% CO_2_. Resistance of GAS to opsonophagocytic killing was assessed by comparing CFU obtained from plating of viable bacteria isolated from killing assays to CFU obtained from GAS incubation in cell culture media in the absence of phagocytes [(CFU obtained in PMNs/CFU obtained in media) × 100]. The percentages of viable bacteria recovered presented were normalized to that of WT 5448 bacteria (set to 100%) under the condition tested. Data presented are the results of at least 3 biological replicates, each performed in triplicate, and results were tested for significance by one-way analysis of variance (ANOVA) with Dunnett’s multiple-comparison test for comparison to the WT GAS 5448.

### Reactive Oxygen and Chlorine Species Stress Assay

H_2_O_2_ assays were performed as previously described with modifications (82, 83). Bacterial strains from overnight cultures were inoculated into fresh THY and grown until mid-log (OD_600_ ∼ 0.4). Bacteria was pelleted by centrifugation, washed 3x in sterile saline, and resuspended in PBS (Hyclone). Bacteria was then treated with 3 mM H_2_O_2_ or 300 µM NaOCl (Chlorox) for 20 min, vortexed for 5 min to break up GAS chains, and drop plated on THY agar plates. The next day, CFUs were counted, and CFU/mL was calculated.

### Ethics statement

All animal work was performed in an Association of Assessment and Accreditation of Laboratory Animal Care (AAALAC)-accredited animal biosafety level 2 (ABSL2) facility at the University of Maryland, College Park. Institutional Animal Care and Use Committee (IACUC)-approved protocols (R-APR-25-11) for humane treatment of animal subjects in accordance with the Office of Laboratory Animal Welfare (OLAW) at NIH, PHS, and the *Guide for the Care and Use of Laboratory Animals* guidelines were used. Extreme care was taken to limit the pain and distress of the animals.

### Subcutaneous Murine infections

Infections were performed using the murine subcutaneous soft tissue model described previously (84). An overnight culture (10 mL) was used to inoculate 10 mL of THY and incubated statically at 37°C until late logarithmic phase (∼OD 0.6 - 0.7). Approximately 2 × 10^9^ CFU/mL, as determined by microscope counts and verified by plating for viable colonies, were used to infect 5- to 6-week-old female CD1 mice (Charles River Laboratories). The mice were anesthetized with ketamine, hair was removed from an ∼3-cm^2^ area of the haunch with Nair (Carter Products), and 100 μL of cell suspension in saline at a sublethal dose (2 x 10^7^ CFU/mouse) or lethal dose (2 × 10^8^ CFU/mouse) was injected subcutaneously (s.c.). Mice were monitored twice daily for 7 d and were euthanized by CO_2_ asphyxiation upon signs of systemic morbidity (i.e., hind leg paralysis, lethargy). Lesion sizes (*L* × *W*) were measured with a caliper and Image J at 48 h post-infection with length (*L*) determined at the longest point of the lesion and width (*W*) as the widest point. Lesion size data were analyzed using Prism (GraphPad Software) and tested for significance using ordinary one-way ANOVA with a Tukey’s multiple comparisons test or Brown-Forsythe and Welch ANOVA with Dunnett’s T3 multiple comparisons test. Survival significance was determined using a log-rank test.

### Hemolysis assay

GAS bacteria were grown in THY or C media supplemented with 10% heat-inactivated horse serum (Gibco). Samples were taken at late log - early stationary and aliquots were immediately frozen at −80°C. The next day, bacterial aliquots were thawed and a 1:10 dilution of bacteria was made in saline. 500 µL of the diluted supernatant was then added to an equal volume of 2.5% (vol/vol) defibrinated sheep red blood cells (RBC, Hardy Diagnostics) and washed three times with sterile phosphate-buffered saline (PBS), pH 7.5. This mixture was incubated at 37°C for 1 h and centrifuged at 500 x g for 10 min to pellet intact RBCs. The supernatant was moved to a new tube and centrifuged at 12,000 x g for 10 min to pellet lysed cell membranes. Supernatants were measured at 541 nm by using a spectrophotometer (Thermo Fisher) to determine release of hemoglobin by lysed RBCs. Percent hemolysis was defined as follows: [(sample *A*− blank *A*)/(100% lysis *A*)] × 100, where *A* is absorbance.

## ACKNOWLEDGEMENTS

We want to thank members of the McIver lab for critical reading of the manuscript. Special thanks to Luis Vega for generating the CpsY mutant in GAS M1T1 5448. We appreciate Yoann Le Breton, Ashton Belew, and Najib El-Sayed allowing us access to unpublished Tn-seq data on GAS M1T1 5448 interaction with human neutrophils.

This work was supported by the National Institute for Allergy and Infectious Diseases grants R01 AI04792 and R21 AI145238 (awarded to K.S.M). A.A.P. was supported in part by a NIAID training grant T32 AI089621.

A.A.P. and K.S.M. contributed to the conceptualization of the project and writing of the draft manuscript. A.A.P. and S.E.D. generated reagents, performed experimentation, and did formal analysis of data. K.S.M. administered the project and acquired funding. A.A.P. was responsible for all visualization of data. All authors reviewed drafts and help edit the final manuscript.

---

**Supplemental Figure S1:**
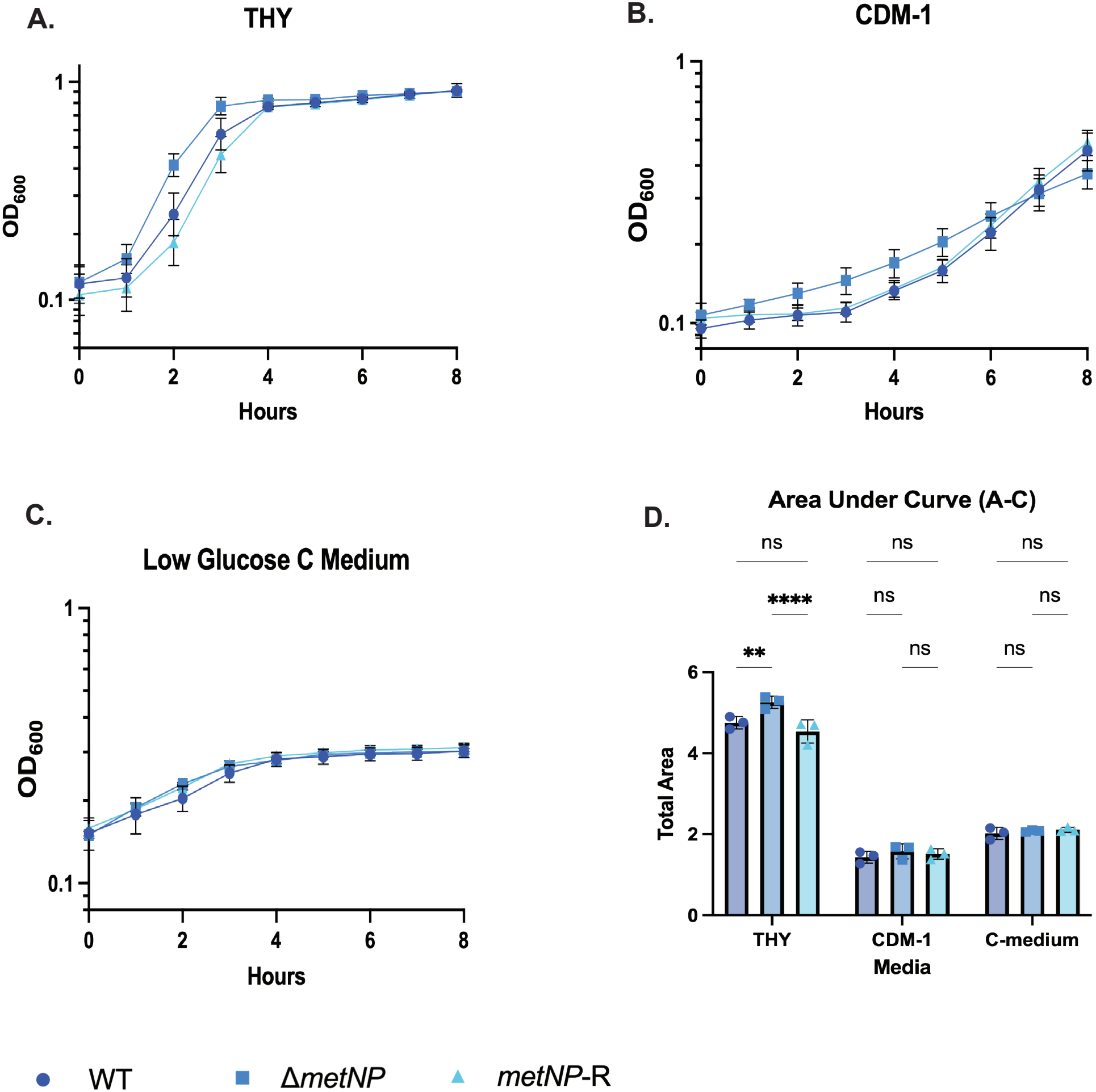
Growth characterization of Δ*metNP* in nutrient rich, chemically defined, and low glucose media. GAS strains were grown in **A)** nutrient rich Todd Hewitt Broth (THY), **B)** nutrient-sufficient Chemically Defined Medium (CDM-1), and **C)** low glucose high peptide C medium as described in the methods. **D)** To measure differences in growth kinetics, area under the curve analyses were determined between 0 and 8 h. A Two-way ANOVA and Tukey’s multiple comparison’s test was performed to determine significance; ** p < 0.002, **** p < 0.0001. Data represents an average of at least 3 biological replicates.

**Supplemental Figure S2:**
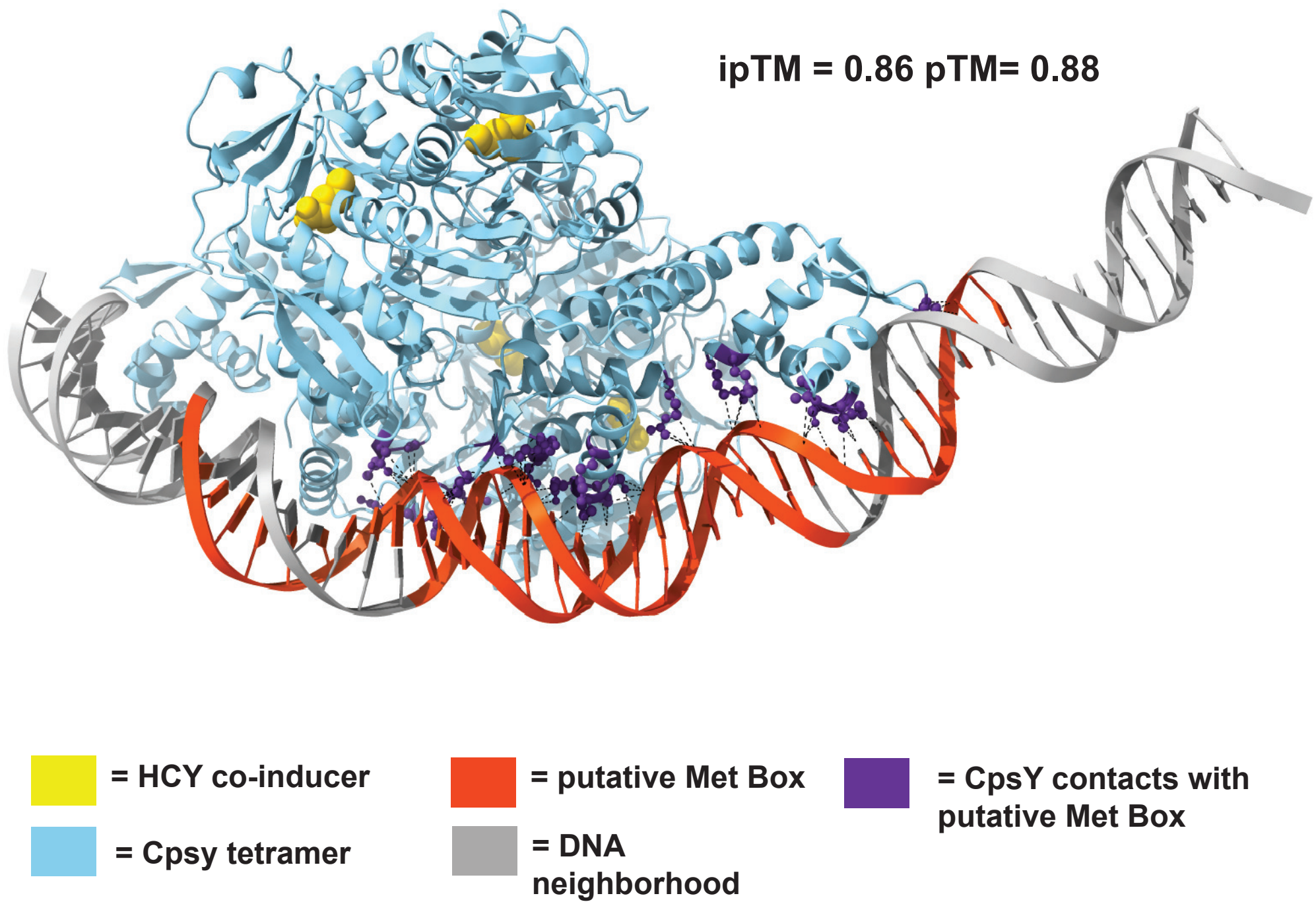
CpsY is predicted to bind the putative Met box upstream of the *metQNP* promoter with high confidence. **A)** AlphaFold 3 model of CpsY tetramer (blue) bound to 4 units of the predicted co-inducer homocysteine (HCY; gold), and a 55 nt oligonucleotide containing the putative Met box (red) upstream of the *metQNP* promoter, flanked with 24 nucleotides upstream and 14 nucleotides downstream (gray). Predicted direct interactions between CpsY tetramer and the Met box are highlighted in purple. Predicted template modeling (pTM) and interface predicted templates scored 0.88 and 0.86 respectively, indicating high-quality predictions.

**Supplemental Figure S3:**
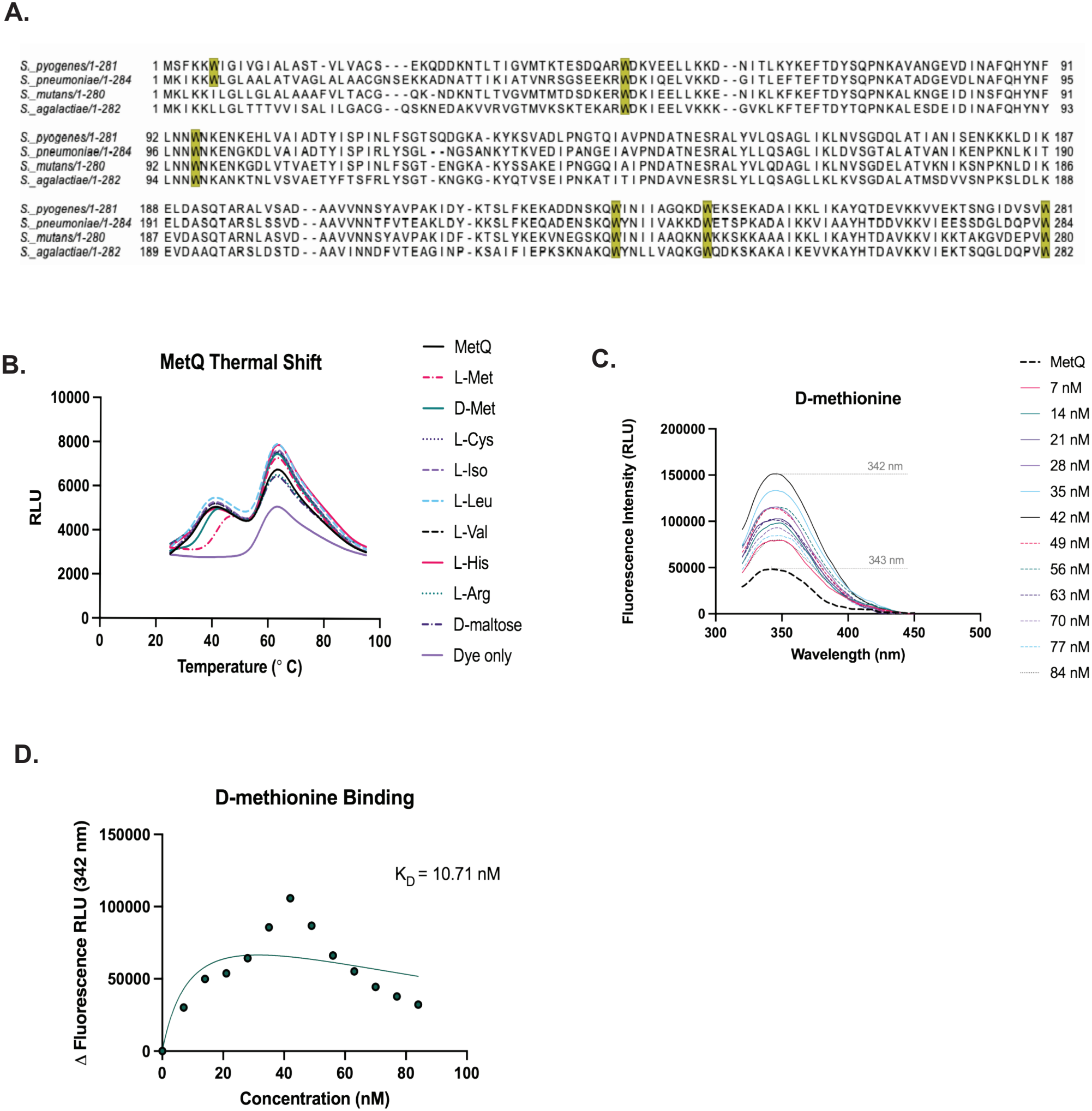
MetQ is stabilized by both enantiomers of methionine and binds D-methionine. **A)** A MAFFT alignment was performed on MetQ protein sequences from GAS (*S. pyogenes*), *S. pneumoniae*, *S. mutans*, and *S. agalactiae* revealing conserved tryptophan residues (highlighted in yellow). **B)** Differential scanning fluorimetry was used to screen amino acid binding candidates. 1 µM purified MetQ-His protein was combined with 20 mM of amino acid substrates. Protein unfolding and melting temperature was monitored by fluorescence. The average across 4 replicates were used to plot RFU melt curves. **C-D)** Intrinsic tryptophan fluorescence spectroscopy was performed to determine binding affinity. 50 nM of purified MetQ-His was combined with differing concentrations of D-methionine and incubated for 10 min at RT°C. MetQ tryptophan residues were excited at 280 nm and an emission spectrum between 320 and 450 nm were collected. **D)** Using fluorescent peaks at 342 nm, a non-linear hybrid-saturation decay curve was plotted to determine the equilibrium disassociation constant (K_D_).

**Supplemental Figure S4:**
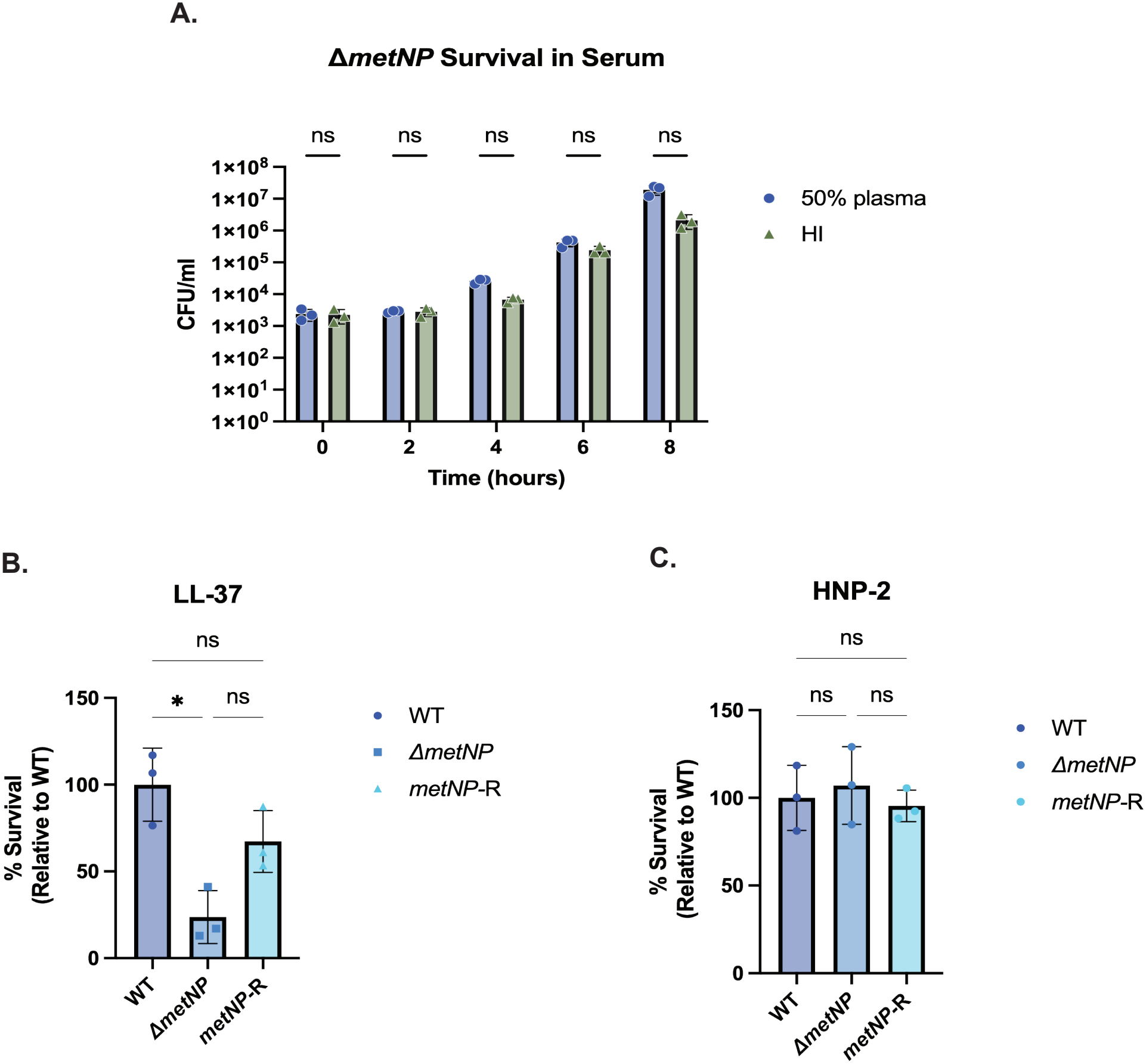
Human serum and antimicrobial activity has mild impacts on Δ*metNP* survival. **A)** Δ*metNP* strain was grown in mRPMI supplemented with either 50% of active human serum or heat inactived serum. Growth and survival of ΔmetNP in serum was determined by CFUs. To assess differences between treatments, a two-way ANOVA with a Šidák multiple comparisons test was performed. **BC)** WT, Δ*metNP*, *metNP*-R strains were grown in RPMI media supplemented with 10% THY for 2 h and then treated with 4 µM of **B)** LL-37 or **C)** Human Neutrophil Peptide 2 (HNP-2) for 4 h before being plated to determine survival relative to WT. A Brown-Forsythe and Welch ANOVA with Dunnett’s T3 multiple comparisons test was performed; *p < 0.03.

**Supplemental Figure S5:**
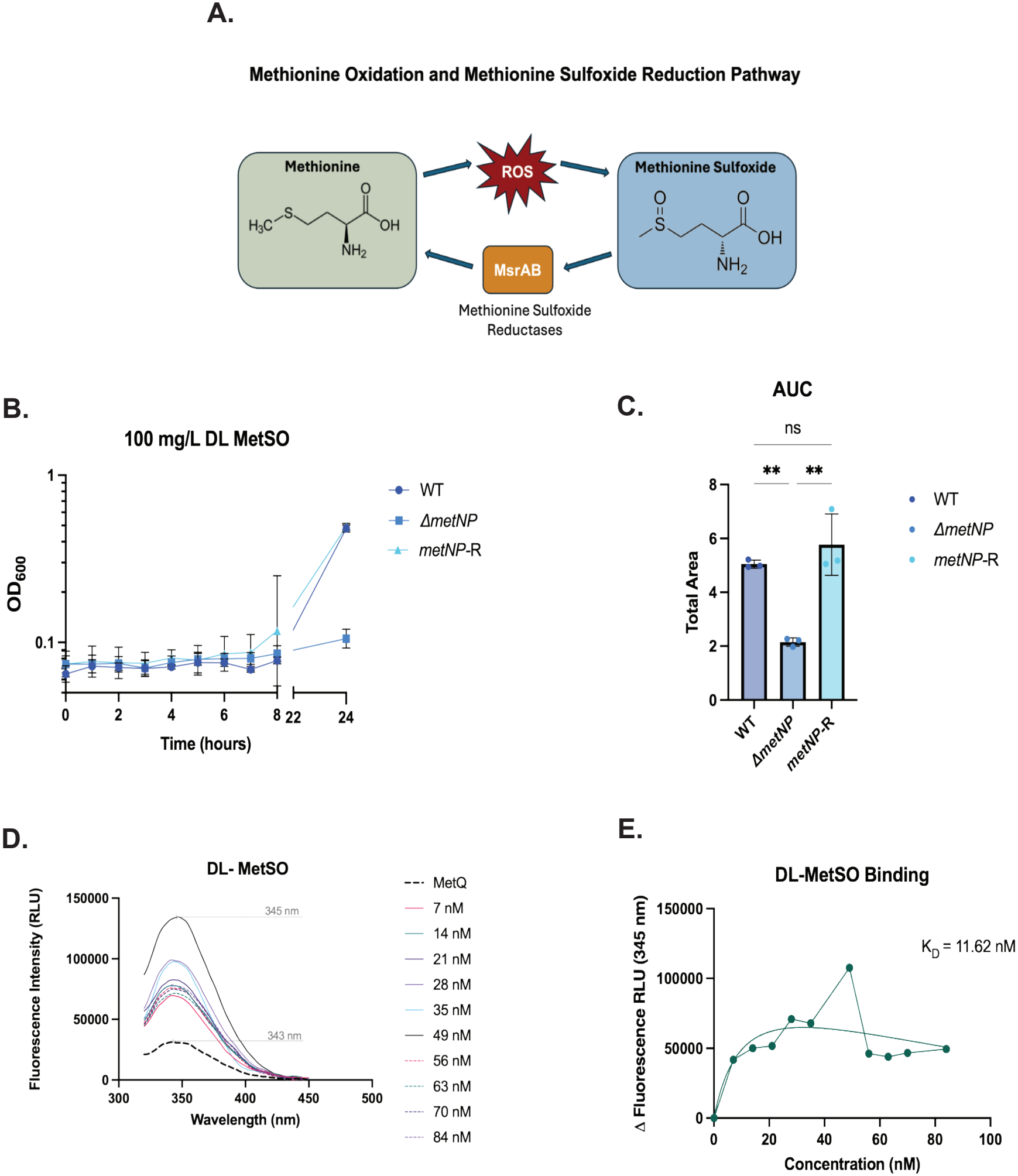
MetQNP binds and imports methionine sulfoxide. **A)** Schematic detailing how free methionine and methionine residues in proteins are readily oxidized by reactive oxygen species forming methionine sulfoxide (MetSO). Methionine sulfoxide reductases (MsrAB) reduce MetSO back into methionine. **B)** WT, Δ*metNP*, *metNP*-R rescue strains were grown in mRPMI supplemented with 100 mg/L DL-MetSO as the only source of methionine. **(C)** To measure differences in growth kinetics, an area under the curve was determined between 0 and 24 h. A One-way ANOVA and Tukey’s multiple comparisons test was performed to determine significance; ** p < 0.002. Data represents an average of at least 3 biological replicates. **(D)** Intrinsic tryptophan fluorescence spectroscopy was performed to determine binding affinity. 50 nM of purified MetQ-His was combined with differing concentrations of DL-methionine (MetSO) and incubated for 10 min at RT °C. MetQ tryptophan residues were excited at 280 nm and an emission spectrum between 320 and 450 nm were collected. **E)** Using fluorescent peaks at 345 nm, a non-linear hybrid-saturation decay curve was plotted to determine the equilibrium disassociation constant (K_D_).

